# Calibre: calibrated inference of context-dependent *cis*-regulatory element–gene links from single-cell multiome data

**DOI:** 10.64898/2026.12.07.772095

**Authors:** Chenxin Flora Jiang, Changhu Wang, Saori Sakaue, Jingyi Jessica Li

## Abstract

Regulatory links between cis-regulatory elements (CREs) and their target genes can vary with biological context. Identifying these links and characterizing their variation are crucial for understanding gene regulation and human disease genetics. Single-cell multiome data offer opportunities to identify CRE–gene links within cell types or states and investigate how these links differ across biological conditions or vary dynamically along cellular trajectories. However, existing methods have primarily focused on identifying CRE–gene links within cell types, with limited support for differential and dynamic inference, and can suffer from confounding, computational burden, and unreliable false discovery rate (FDR) control. Here we introduce Calibre, a unified statistical framework for FDR-calibrated inference of context-dependent CRE–gene links from single-cell multiome data. Calibre supports three complementary inference tasks: cell-type-specific link inference within cell types, differential link inference between biological conditions or cell types, and dynamic link inference along cellular trajectories. Calibre combines flexible generalized linear models that accommodate diverse experimental designs with a semi-parametric synthetic-null calibration strategy for reliable FDR control. Across extensive benchmarks, Calibre demonstrated reliable FDR control, high power, and computational efficiency, even under settings of model misspecification. For cell-type-specific inference, across eleven single-cell multiome datasets comprising 334,756 cells in 37 cell-type populations, Calibre outperformed competing methods in orthogonal validation: its inferred CRE–gene links were more enriched for promoter capture Hi-C interactions and fine-mapped eQTLs, and its linked CREs were more enriched for fine-mapped GWAS and nonbenign ClinVar variants. Calibre also prioritized candidate target genes of disease-associated noncoding variants in relevant cell types. For differential inference, Calibre revealed Alzheimer’s disease-associated regulatory changes beyond conventional differential expression and chromatin accessibility analyses. For dynamic inference, Calibre revealed diverse regulatory patterns during hematopoietic differentiation, including concordant and divergent dynamics between erythroid and megakaryocytic trajectories.

## 1 Introduction

Gene expression is regulated by *cis*-regulatory elements (CREs), including promoters and enhancers, whose regulatory effects on target-gene expression depend on biological context [1, 2]. These regulatory effects may vary across cell types, between biological conditions, and along cellular state transitions [3, 4]. Genome-wide association studies (GWAS) have identified numerous genetic variants associated with complex traits and diseases [5], yet approximately 90% of associated variants lie in noncoding regions [6], and their target genes and regulatory mechanisms remain largely unknown [7, 8]. Some GWAS-associated variants may affect gene expression through CREs [9]. Therefore, identifying CRE–gene links and characterizing their variation with biological context are important for understanding gene regulatory programs [10, 11] and prioritizing candidate target genes of GWAS-associated variants in relevant contexts [12].

Experimental and computational approaches have been developed to study CRE–gene links [11, 13]. In particular, computational methods have integrated epigenomic, transcriptomic, and chromatin-interaction data from bulk samples to construct gene regulatory maps [12, 14, 15]. However, bulk measurements from heterogeneous tissues aggregate signals across cell types, potentially obscuring regulatory relationships restricted to particular cell types. Moreover, even within a given cell type, CRE–gene links may vary with biological conditions or cellular states, and bulk-based regulatory maps may also overlook such variation. Advances in single-cell multiome (scMultiome) technologies enable joint measurement of chromatin accessibility (scATAC-seq) and gene expression (scRNA-seq) within the same cells [16–18]. These paired measurements enable inference of CRE–gene links within specific cell types or states and investigation of how these links differ between biological conditions or cell types and vary along cellular trajectories. These opportunities motivate two complementary perspectives on context-dependent CRE–gene link inference: *within-context inference*, which identifies CRE–gene links in a given biological context, and *between-context inference*, which characterizes how these links vary with context. Specifically, within-context inference includes cell-type-specific CRE–gene link inference within a given cell type, while between-context inference encompasses differential link inference between biological conditions or cell types and dynamic link inference along cellular trajectories.

Recent computational approaches for studying CRE–gene links in scMultiome data can be broadly categorized into supervised prediction and statistical inference. Supervised prediction methods leverage external training data to learn regulatory relationships and predict regulatory links in new biological contexts. For example, scE2G [19] uses CRISPR perturbation data to train models for predicting enhancer–gene links from scATAC-seq or scMultiome data, whereas pgBoost [20] integrates scores from existing CRE–gene linking methods with genomic distance using fine-mapped eQTL training data to predict variant–gene links. By leveraging external regulatory evidence, some methods can predict CRE–gene links when paired scMultiome measurements are unavailable. In contrast, statistical inference methods aim to identify CRE–gene links directly from the observed scMultiome data without requiring external training data on regulatory links.

Existing statistical inference methods primarily address cell-type-specific link inference, with limited support for differential and dynamic link inference. Signac [21] computes CRE–gene correlations and assesses their significance against matched background peaks, but does not explicitly adjust for technical and biological covariates. scMultiMap [22] uses a joint latent-variable model to estimate CRE–gene correlations and derive analytical *p*-values while accounting for sequencing depth and between-sample variation. Although scMultiMap supports differential link inference through permutation-based testing, it is computationally intensive, and it does not support adjustment for additional user-specified covariates. In contrast to these correlation-based methods, SCENT [23] uses a Poisson generalized linear model (GLM) that accommodates flexible covariate adjustment, but its bootstrap-based inference is computationally expensive for genome-wide analysis. Neither Signac nor SCENT directly supports differential or dynamic link inference, and scMultiMap does not support dynamic link inference. Moreover, our benchmark evaluations reveal inadequate false discovery rate (FDR) control by some existing methods for cell-type-specific link inference (Fig. 2a,b) and by scMultiMap for differential link inference (Fig. 4a,c). These limitations motivate a unified statistical framework that supports both within-context and between-context inference while providing flexible covariate adjustment, reliable FDR control, and computational efficiency.

To address these challenges, we develop **Calibre**, a unified and computationally efficient statistical framework for FDR-calibrated inference of context-dependent CRE–gene links from scMultiome data. Rather than relying on supervised prediction with external training data, Calibre supports both within-context and between-context inference directly from scMultiome data, as illustrated by three representative tasks: cell-type-specific, differential, and dynamic link inference. These tasks are formulated within a unified GLM-based modeling and FDR calibration framework that can accommodate other inference questions involving CRE–gene links and their variation with biological context. Calibre uses Poisson GLMs, with negative binomial (NB) GLMs as an alternative, to model CRE–gene associations and their variation with biological context, accommodating diverse experimental designs through flexible model specifications and adjustment for user-specified technical and biological covariates. To calibrate FDR, Calibre generates synthetic null data through a semi-parametric technique called standardized Pearson residual resampling, applies the same GLM-based testing procedure to the original and synthetic null data, and combines their test statistics to calibrate discovery thresholds for FDR control.

Across simulations under Poisson, NB, and zero-inflated NB data-generating models, Calibre maintained reliable FDR control and high power across all three inference tasks, even under the evaluated settings of model misspecification. Permutation-based null benchmarks further supported its FDR calibration for cell-type-specific and differential inference. Calibre is also computationally efficient, particularly compared with methods relying on repeated bootstrap or permutation procedures. We next evaluated Calibre on diverse scMultiome data. For cell-type-specific inference, we evaluated Calibre across eleven scMultiome datasets comprising 334,756 cells in 37 cell-type populations from immune, brain, pituitary, heart, skin, and kidney tissues. Calibre showed stronger support than competing methods in evaluations using orthogonal evidence: its inferred CRE–gene links were more enriched for promoter capture Hi-C and fine-mapped eQTLs, and its linked CREs were more enriched for fine-mapped GWAS and nonbenign ClinVar variants. Beyond these evaluations, case studies at disease-associated loci illustrated Calibre’s ability to link noncoding variants to target genes in relevant cell types, supported by functional evidence. For differential link inference, Calibre identified changes in CRE–gene links between disease states and between cell types in Alzheimer’s disease data, uncovering neuronal and synaptic regulatory alterations beyond conventional differential expression and chromatin accessibility analyses, including findings at the *KANSL1* and *CLU* loci. For dynamic link inference, Calibre revealed distinct patterns of CRE–gene links along erythroid and megakaryocytic differentiation trajectories in human hematopoietic progenitors, supported by independent experimental evidence.

## 2 Results

### 2.1 Overview of Calibre

Calibre is a unified statistical framework for FDR-calibrated inference of context-dependent CRE–gene links from scMultiome data. Here, the context of interest can be defined by cell type, biological condition, or cellular state along a trajectory, each of which can be studied under diverse experimental designs (Fig. 1a). By leveraging paired measurements of chromatin accessibility (scATAC-seq) and gene expression (scRNA-seq) in the same cells, Calibre infers associations between CRE accessibility and gene expression and characterizes how these associations vary with biological context (Fig. 1b). To this end, Calibre takes as input CRE accessibility and gene expression matrices, the biological context of interest, and user-specified technical and biological covariates reflecting the experimental design, such as batch, donor, sex, and age (Fig. 1c).

**Fig. 1:**
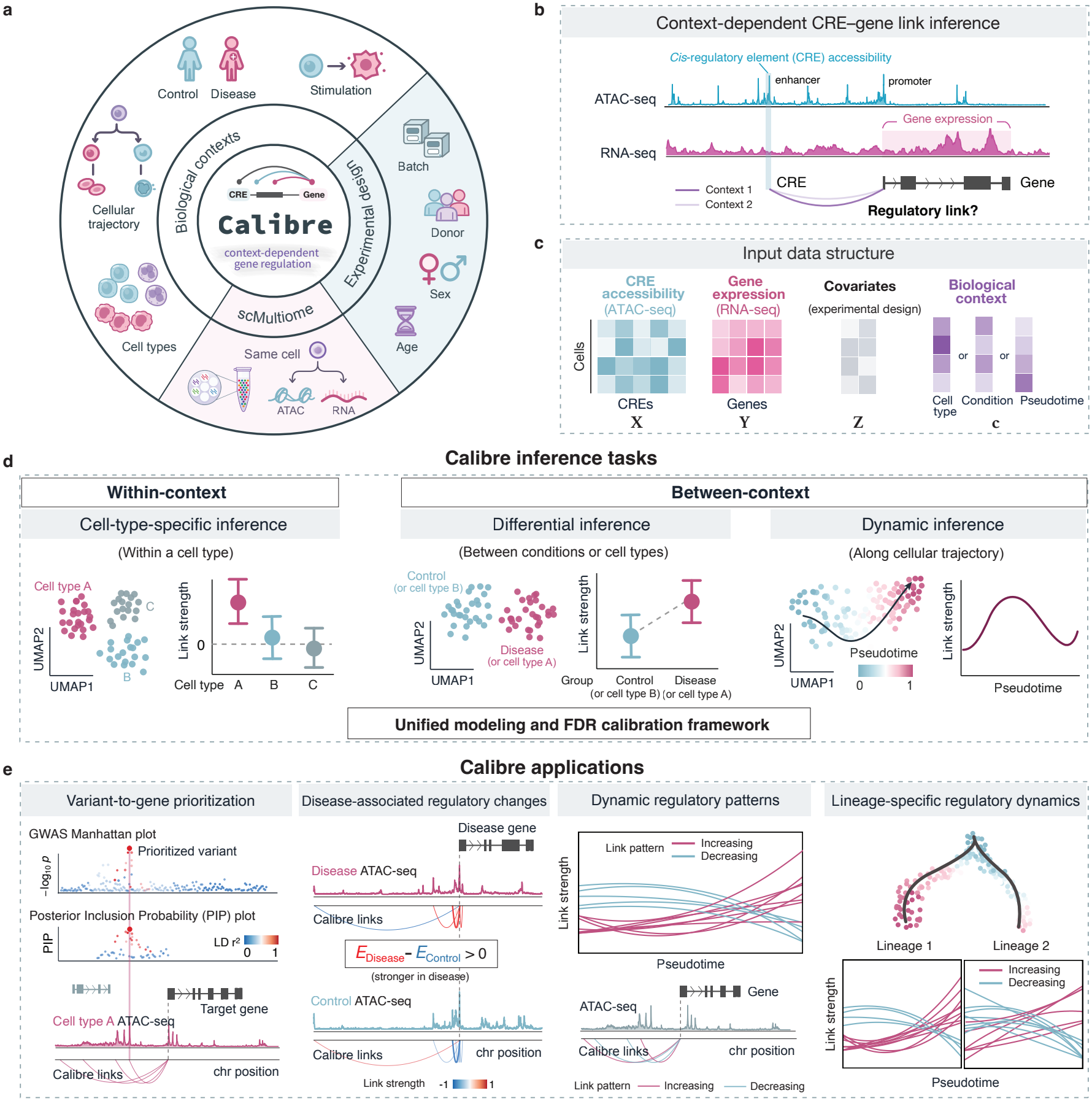
Overview of Calibre. **(a)** Calibre is a unified statistical framework for context-dependent CRE–gene link inference from scMultiome data, supporting diverse biological contexts and experimental designs. **(b)** Calibre addresses the problem of context-dependent CRE–gene link inference: identifying associations between CRE accessibility and gene expression and characterizing how these associations vary with biological context. **(c)** Input data structure of Calibre: CRE accessibility matrix **X**, gene expression matrix **Y**, user-specified technical and biological covariates **Z** reflecting the experimental design, and biological context **c** representing cell type, biological condition, or pseudotime (Methods). **(d)** Calibre supports three inference tasks from two complementary perspectives: within-context inference encompasses cell-type-specific link inference, which identifies significant CRE–gene links within a given cell type; between-context inference encompasses differential link inference, which tests whether CRE–gene associations differ between biological conditions or cell types, and dynamic link inference, which tests whether CRE–gene associations vary along cellular trajectories. All three tasks share a unified GLM-based modeling and FDR calibration framework. **(e)** Representative downstream applications of Calibre. Cell-type-specific links can be integrated with GWAS fine-mapping results to prioritize candidate target genes of trait- or disease-associated noncoding variants in relevant cell types. Differential links can reveal disease-associated regulatory changes. Dynamic links can reveal diverse patterns of regulatory changes along cellular trajectories and characterize lineage-specific regulatory dynamics.

Calibre approaches context-dependent CRE–gene link inference from two complementary perspectives: within-context inference to identify links in specific biological contexts, and between-context inference to characterize how CRE–gene associations vary with context. We demonstrate these two perspectives through three representative inference tasks (Fig. 1d and Table 1). Within-context inference focuses on (i) cell-type-specific link inference, which identifies significant CRE–gene associations within a given cell type, whereas between-context inference encompasses (ii) differential link inference, which tests whether CRE–gene associations differ between groups (e.g., biological conditions or cell types), and (iii) dynamic link inference, which tests whether CRE–gene associations vary along cellular trajectories.

**Table 1:** Two inference perspectives and three inference tasks supported by Calibre. Within-context inference identifies CRE–gene links in specific biological contexts, whereas between-context inference characterizes how CRE–gene associations vary with context. Each inference task addresses a distinct biological question with a corresponding statistical target and null hypothesis.

| **Inference perspective** | **Inference task** | **Biological question** | **Statistical target** | **Null hypothesis** |
|---|---|---|---|---|
| Within-context | Cell-type-specific | Is a CRE associated with a gene within a given cell type? | CRE–gene association within a cell type | Zero association |
| Between-context | Differential | Does a CRE–gene association differ between groups (e.g., biological conditions or cell types)? | Difference in CRE–gene association between groups | Equal associations between groups |
|  | Dynamic | Does a CRE–gene association vary along a cellular trajectory? | Variation in CRE–gene association along pseudotime | Constant association along pseudotime |

Across these three inference tasks, Calibre employs a unified GLM-based modeling and FDR calibration framework (Fig. 1d; Methods). For modeling, Calibre uses Poisson GLMs (or alternatively NB GLMs) to characterize CRE–gene associations and their variation with biological context, with task-specific model specifications and parameters of interest (Supplementary Table S1). This modeling framework accommodates diverse experimental designs through adjustment for user-specified covariates. For FDR calibration, Calibre generates synthetic null data by removing the fitted effect of interest and resampling standardized Pearson residuals, applies the same GLM-based testing procedure to the original and synthetic null data in parallel, and combines their test statistics to calibrate discovery thresholds for FDR control. This empirical calibration strategy reduces reliance on theoretical *p*-values and improves the robustness of FDR control to model misspecification, as demonstrated by our simulations across all three inference tasks (Fig. 2a, Fig. 4a, and Fig. 5a).

**Fig. 2:**
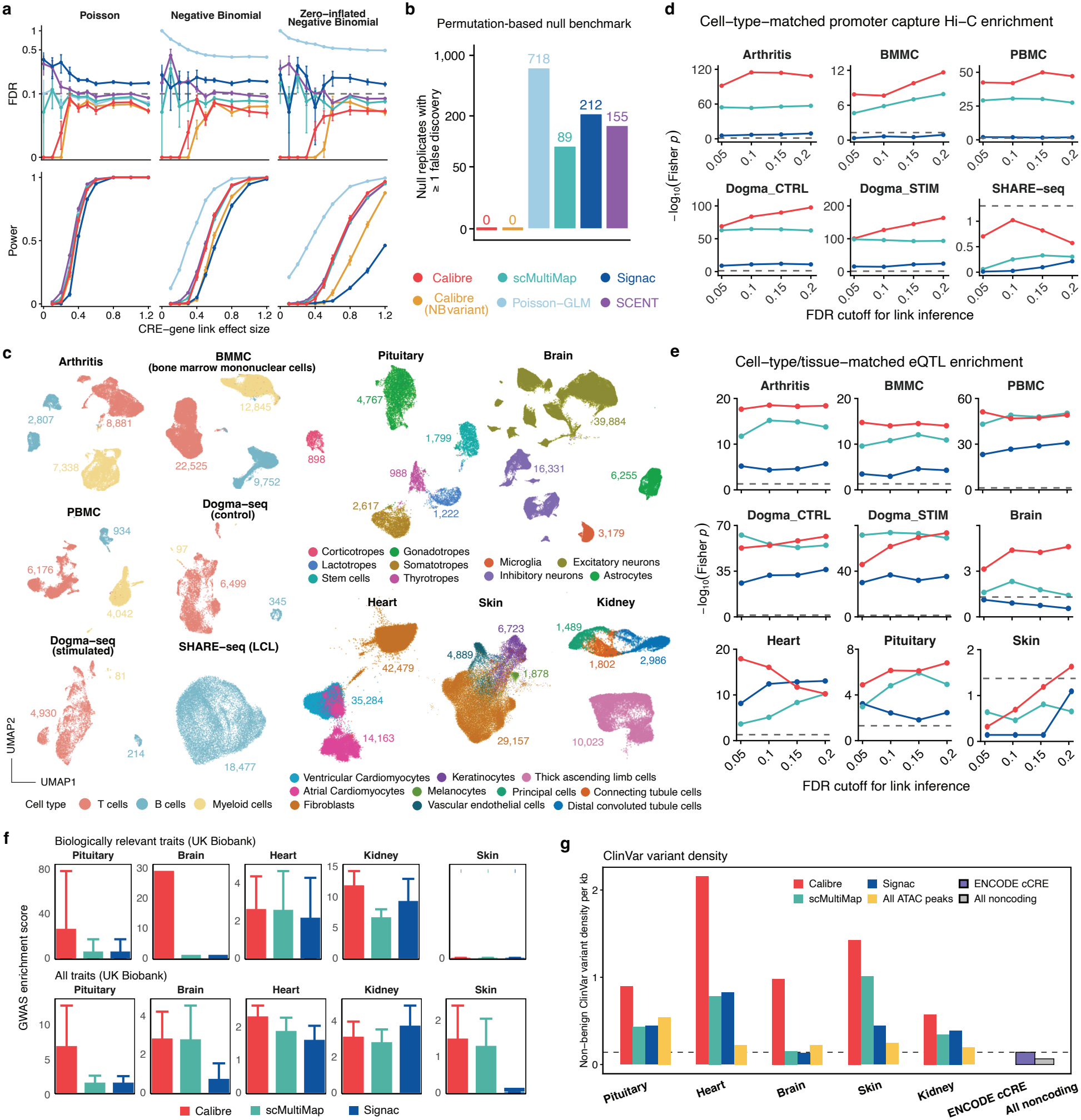
Calibre provides calibrated and powerful inference of cell-type-specific CRE–gene links. **(a)** FDR and power under Poisson, NB, and zero-inflated NB data-generating models for *n*_cell_ = 100 across a range of CRE–gene link effect sizes, averaged over 30 replicates. Error bars indicate standard errors across replicates. The dashed horizontal line indicates the target FDR level of 0.1. **(b)** Permutation-based null benchmark using 1,000 null replicates generated by permuting peak accessibility in T cells from a real PBMC scMultiome dataset. Bars show the number of replicates with at least one false discovery at an FDR threshold of 0.05. **(c)** UMAP visualization of the eleven scMultiome datasets used for real-data evaluation, comprising 334,756 cells across 37 cell-type populations. **(d)** Enrichment of significant CRE–gene pairs for cell-type-matched PCHi-C interactions across six immune-related datasets at the dataset level. **(e)** Enrichment of significant CRE–gene pairs for fine-mapped eQTLs (OneK1K for the immune-related datasets and GTEx for the remaining tissue datasets). In both **(d)** and **(e)**, the *y*-axis shows *−* log_10_ of the one-sided Fisher exact *p*-value across significance FDR cutoffs. **(f)** Enrichment of method-specific CREs for fine-mapped GWAS variants from UK Biobank across biologically relevant traits (top) and all traits (bottom). Bars show the overall enrichment score averaged across traits, and error bars indicate 95% confidence intervals obtained by bootstrap resampling of traits. **(g)** Density of nonbenign noncoding ClinVar variants within CREs identified by each method and three broader reference annotations (all ATAC peaks, ENCODE cCREs, and all noncoding regions).

These three inference tasks enable diverse downstream applications (Fig. 1e). Cell-type-specific CRE–gene links can be integrated with GWAS fine-mapping results to prioritize candidate target genes of trait- or disease-associated noncoding variants in relevant cell types. Differential links can reveal changes in CRE–gene associations across biological conditions or cell types that may not be captured by conventional differential expression or chromatin accessibility analyses alone. Dynamic links can reveal diverse patterns of regulatory changes along cellular trajectories, such as increasing or decreasing CRE–gene association strengths, and characterize lineage-specific regulatory dynamics during cell differentiation.

### 2.2 Calibre provides calibrated and powerful inference of cell-type-specific CRE–gene links

We first evaluated the statistical performance of Calibre for within-context inference, focusing on cell-type-specific CRE–gene link inference using simulations and a permutation-based null benchmark. Across simulations under Poisson, NB, and zero-inflated NB GLMs for data generation, Calibre maintained reliable FDR control and high power across a range of CRE–gene association effect sizes and cell numbers (Fig. 2a and Supplementary Fig. S1; Supplementary Methods S1.3). Notably, under model misspecification (using Poisson GLM as the model when the data-generating model is NB GLM or zero-inflated NB GLM), Calibre remained well calibrated, whereas the standard Poisson GLM, which relies on conventional model-based inference without Calibre’s synthetic-null calibration, showed substantial FDR inflation. Signac also failed to control the FDR in most settings, and SCENT and scMultiMap showed FDR inflation at small effect sizes. Calibre was also substantially faster than SCENT and Signac, although slower than scMultiMap (Supplementary Fig. S2).

To assess false-discovery control under a realistic data structure, we constructed 1,000 null replicates by permuting peak accessibility in a real scMultiome dataset [24] (Supplementary Methods S1.4). Because all tested CRE–gene pairs were null by construction, any discovery was false, and FDR in this benchmark equals the probability of making at least one discovery. We therefore evaluated the proportion of null replicates containing any discoveries. Calibre was the only method with no false discoveries across all 1,000 null replicates (Fig. 2b). Given SCENT’s high computational cost (1.48 *×* 10^7^ CPU-seconds, equivalent to approximately 171 CPU-days, for a dataset of 2,000 cells [23]), we excluded it from the large-scale real-data evaluations below.

We then evaluated Calibre’s ability to identify CRE–gene links within diverse cellular contexts using eleven scMultiome datasets comprising 334,756 cells across 37 cell-type populations, which cover a broad range of immune, neuronal, endocrine, cardiac, epithelial, and renal cell populations (Fig. 2c and Supplementary Table S2). These included six immune-related datasets: arthritis tissue [23], bone marrow mononuclear cells (BMMC) [25], peripheral blood mononuclear cells (PBMC) [24], control and stimulated T cells from Dogma-seq [26], and lymphoblastoid cells from SHARE-seq [18]. The remaining five datasets covered pituitary [27], brain [28], heart [29], skin [30], and kidney [31] tissues.

Across these datasets, we assessed the biological relevance of Calibre-identified cell-type-specific CRE–gene links using four sources of orthogonal evidence: promoter capture Hi-C (PCHi-C) and fine-mapped expression quantitative trait loci (eQTLs) at the link level, and fine-mapped GWAS and ClinVar variants at the CRE level. For link-level evaluations, we compared CRE–gene links identified by Calibre, scMultiMap, and Signac at four FDR cutoffs (0.05, 0.1, 0.15, and 0.2), using reference evidence from corresponding cell types or tissues where available.

For PCHi-C evaluation, we compared CRE–gene links identified in T-cell, B-cell, and myeloid populations across the six immune-related scMultiome datasets with PCHi-C interactions measured in corresponding primary human hematopoietic cell types [32]. Enrichment was evaluated separately for each cell type and at the dataset level by aggregating results across cell types (Methods). Calibre generally showed stronger statistical evidence of enrichment for PCHi-C-supported CRE–gene pairs than competing methods (Fig. 2d, Supplementary Fig. S4 and Supplementary Fig. S3a). For example, in the BMMC dataset at an FDR cutoff of 0.1, enrichment was more statistically significant for Calibre (*p* = 2.25 *×* 10^*−*8^) than for scMultiMap (*p* = 1.41 *×* 10^*−*6^) and Signac (*p* = 0.223) (Fig. 2d).

For eQTL evaluation, we used fine-mapped eQTLs from OneK1K [33] as cell-type-specific reference evidence for the immune-related scMultiome datasets and fine-mapped eQTLs from GTEx [34] as tissue-specific reference evidence for the remaining datasets. Enrichment was evaluated at the dataset level by aggregating results across cell types within each dataset (Methods). Calibre-identified CRE-gene links generally showed stronger statistical evidence of enrichment for fine-mapped eQTLs than competing methods (Fig. 2e and Supplementary Fig. S3b).

At the CRE level, we compared CREs involved in significant links identified by Calibre, scMultiMap, and Signac at an FDR cutoff of 0.1. We first examined whether these CREs were enriched for fine-mapped GWAS variants. Using data from FinnGen [35] and UK Biobank [36], we evaluated enrichment for both biologically relevant traits and all available traits in the pituitary, brain, heart, skin, and kidney datasets (Methods; Supplementary Table S4). For the brain dataset, we additionally evaluated enrichment using two Alzheimer’s disease GWAS reference sets [37, 38]. Calibre-identified CREs showed stronger enrichment for fine-mapped GWAS variants than those identified by competing methods across most tissues and traits (Fig. 2f and Supplementary Fig. S5a,b).

Finally, we evaluated the density of clinically reported nonbenign noncoding variants from ClinVar [39] within CREs identified by each method (Methods). Calibre-identified CREs showed higher ClinVar variant densities than those identified by competing methods and three reference annotations: all ATAC peaks in each dataset, ENCODE cCREs [40], and all noncoding genomic regions (Fig. 2g).

### 2.3 Calibre prioritizes candidate target genes of disease-associated noncoding variants in relevant cell types

An important application of cell-type-specific CRE–gene link inference is to connect disease-associated noncoding variants to candidate target genes in biologically relevant cell types. To demonstrate this application, we integrated Calibre-identified cell-type-specific CRE–gene links with disease-associated variants. At the autoimmune disease-associated *IL2RA* locus (10p15.1), Calibre identified a link between a CRE containing rs61839660 and *IL2RA* in arthritis T cells at an FDR cutoff of 0.1, whereas neither scMultiMap nor Signac identified this link (Fig. 3a). The variant rs61839660 has been fine-mapped in multiple autoimmune diseases, including type 1 diabetes (posterior inclusion probability (PIP) = 0.143), atopic dermatitis (PIP = 0.255), and inflammatory bowel disease (PIP=0.999) [41] (Supplementary Fig. S6a). Independent functional evidence supports the inferred CRE–*IL2RA* link: the rs61839660-containing region physically interacts with the *IL2RA* promoter in primary CD4^+^ T cells [42], and CRISPR perturbation of this enhancer alters *IL2RA* expression [12, 43]. At the variant level, allele-specific reporter assays, response eQTL analyses, and endogenous knock-in experiments further showed that rs61839660 alters stimulation-responsive *IL2RA* regulation in T cells [43].

**Fig. 3:**
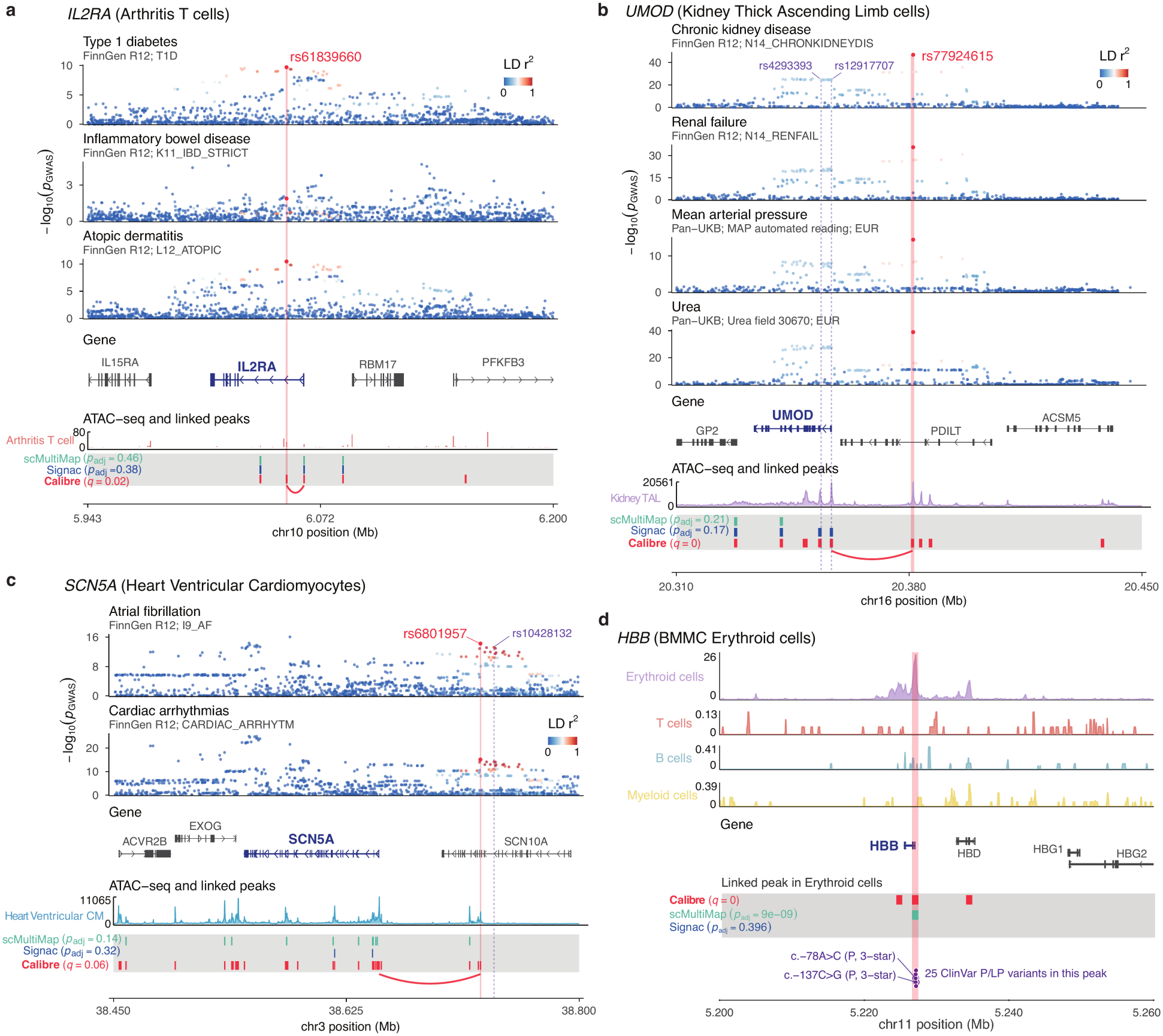
Calibre links disease-associated variants to target genes in relevant cell types. **(a)** rs61839660 at the *IL2RA* locus was prioritized by the arthritis T-cell Calibre CRE–gene map for type 1 diabetes, inflammatory bowel disease, and atopic dermatitis, but not by scMultiMap or Signac. The top three panels are regional GWAS plots, with the *x*-axis for genomic position and the *y*-axis for *−* log_10_(*p*_GWAS_). Dot colors indicate linkage disequilibrium (LD) *r*^2^ with the prioritized variant, highlighted by the red vertical stripe. The middle panel shows gene annotations. The bottom panel shows aggregated ATAC–seq accessibility (top) and CRE–gene links identified by each method (bottom, gray background), with red arcs highlighting selected Calibre links. The left-hand labels report the Calibre *q*-value and the scMultiMap and Signac adjusted *p*-values for the highlighted link. **(b)** At the *UMOD* locus, multiple CREs were prioritized and linked to *UMOD* in kidney thick ascending limb cells by Calibre, including promoter-proximal CREs containing rs4293393 and rs12917707 and a distal CRE containing rs77924615. The top four panels are GWAS regional plots for chronic kidney disease, renal failure, mean arterial pressure, and urea. The remaining panels are shown as in **(a). (c)** At the *SCN5A–SCN10A* locus, rs6801957 and rs10428132 were both supported by GWAS fine-mapping for atrial fibrillation and cardiac arrhythmias, but only the rs6801957-containing CRE was linked to *SCN5A* in ventricular cardiomyocytes by Calibre. The top two panels are GWAS regional plots for atrial fibrillation and cardiac arrhythmias. The remaining panels are shown as in **(a). (d)** At the *HBB* locus, Calibre linked a promoter-like CRE containing 25 pathogenic or likely pathogenic ClinVar variants to *HBB* in erythroid cells from the BMMC dataset. Two variants with three-star ClinVar review status (expert panel-reviewed), c.-78A>C and c.-137C>G, are highlighted. The top panel shows aggregated ATAC–seq accessibility in four cell types. The middle panel shows gene annotations. The bottom panel shows peaks linked to target genes by each method (gray background).

At the kidney disease-associated *UMOD* locus (16p12.3), Calibre identified 15 CRE–*UMOD* links in thick ascending limb cells at an FDR cutoff of 0.1. Among these, we highlight three links involving disease-associated variants: two promoter-proximal CREs containing rs4293393 and rs12917707, respectively, and a distal CRE containing rs77924615 (Fig. 3b). Of these three links, scMultiMap identified none, whereas Signac identified only the two promoter-proximal links. Previous genetic and functional studies have associated the rs4293393–rs12917707 haplotype with *UMOD* expression, with luciferase reporter assays showing that the rs4293393 risk allele increased *UMOD* promoter activity [44, 45]. Of particular interest, the distal CRE linked by Calibre contains rs77924615, a fine-mapped variant with PIP *≈* 1 for chronic kidney disease, renal failure, mean arterial pressure, and urea (Supplementary Fig. S6b). This distal CRE–*UMOD* link is supported by kidney cortex Hi-C data showing chromatin contact between the CRE and the *UMOD* promoter [46]. Additional functional evidence showed that the rs77924615-G allele increased reporter activity in dual-luciferase assays and was associated with higher *UMOD* expression in renal tubulointerstitium, higher UMOD protein levels in renal tubular epithelial cells, and higher urinary uromodulin levels [47]. Thus, Calibre recovered both promoter-proximal and distal regulatory links supported by independent evidence.

We next examined the *SCN5A–SCN10A* locus (3p22.2), which is associated with atrial fibrillation and cardiac arrhythmias. Fine-mapping results left multiple plausible variants, including rs6801957 and rs10428132, which are in near-complete linkage disequilibrium (LD *r*^2^ = 0.99). Their respective PIPs were 0.484 and 0.129 for atrial fibrillation and 0.305 and 0.124 for cardiac arrhythmias (Supplementary Fig. S6c). In ventricular cardiomyocytes, Calibre linked an rs6801957-containing CRE to *SCN5A* at an FDR cutoff of 0.1, whereas neither scMultiMap nor Signac identified this link; no corresponding link was identified for rs10428132 (Fig. 3c). Although rs6801957 lies within an intron of *SCN10A*, the Calibre-inferred target gene, *SCN5A*, is approximately 76 kb away. This Calibre-identified link is consistent with previous 4C–seq and BAC transgenic enhancer-deletion experiments in mice [48], as well as CRISPRa experiments in human iPSC-derived cardiomyocytes [49], supporting a regulatory relationship between the rs6801957-containing enhancer and *SCN5A*. At the variant level, luciferase reporter assays, transcription factor (TF) binding experiments, and transgenic zebrafish and mouse enhancer-reporter assays showed that the rs6801957-A allele reduces enhancer activity [48, 50], consistent with lower *SCN5A* expression observed in human cardiac eQTL data [48].

Beyond common variants associated with complex traits and diseases, we investigated whether Calibre could recover regulatory links involving pathogenic variants associated with Mendelian disorders. At the *HBB* locus, Calibre linked a promoter-like CRE to *HBB* in erythroid cells from the BMMC dataset (Fig. 3d). This CRE overlapped 25 ClinVar variants classified as pathogenic or likely pathogenic. Among them, two rare variants associated with beta-thalassemia, c.-78A>C and c.-137C>G, were classified as pathogenic by the ClinGen Hemoglobinopathy Variant Curation Expert Panel (three-star ClinVar review status; Fig. 3d). Previous functional studies established that c.-78A>C disrupts the *HBB* promoter’s TATA box and reduces transcription, whereas c.-137C>G disrupts the proximal CACCC element and impairs erythroid nuclear factor binding [51, 52]. This example demonstrates that Calibre can recover CRE–gene links involving clinically established pathogenic regulatory variants.

Together, these case studies illustrate Calibre’s ability to prioritize candidate target genes of disease-associated noncoding variants in relevant cell types and recover CRE–gene links supported by independent chromatin-interaction and functional evidence.

### 2.4 Calibre identifies differential regulatory links in Alzheimer’s disease

We next evaluated Calibre for differential CRE–gene link inference between biological conditions or cell types. We first assessed FDR control, power, and computational efficiency using simulations and a permutation-based null benchmark. Across simulations under Poisson, NB, and zero-inflated NB GLMs for data generation, Calibre was the only method that consistently maintained valid FDR control while retaining high power across a range of differential-link effect sizes and cell numbers (Fig. 4a and Supplementary Fig. S7; Supplementary Methods S1.3). Calibre was also substantially faster than scMultiMap (Fig. 4b). In the permutation-based null benchmark, Calibre made no false discoveries across 1,000 null replicates, whereas scMultiMap and the standard Poisson GLM made at least one false discovery in every replicate (Fig. 4c; Supplementary Methods S1.4).

**Fig. 4:**
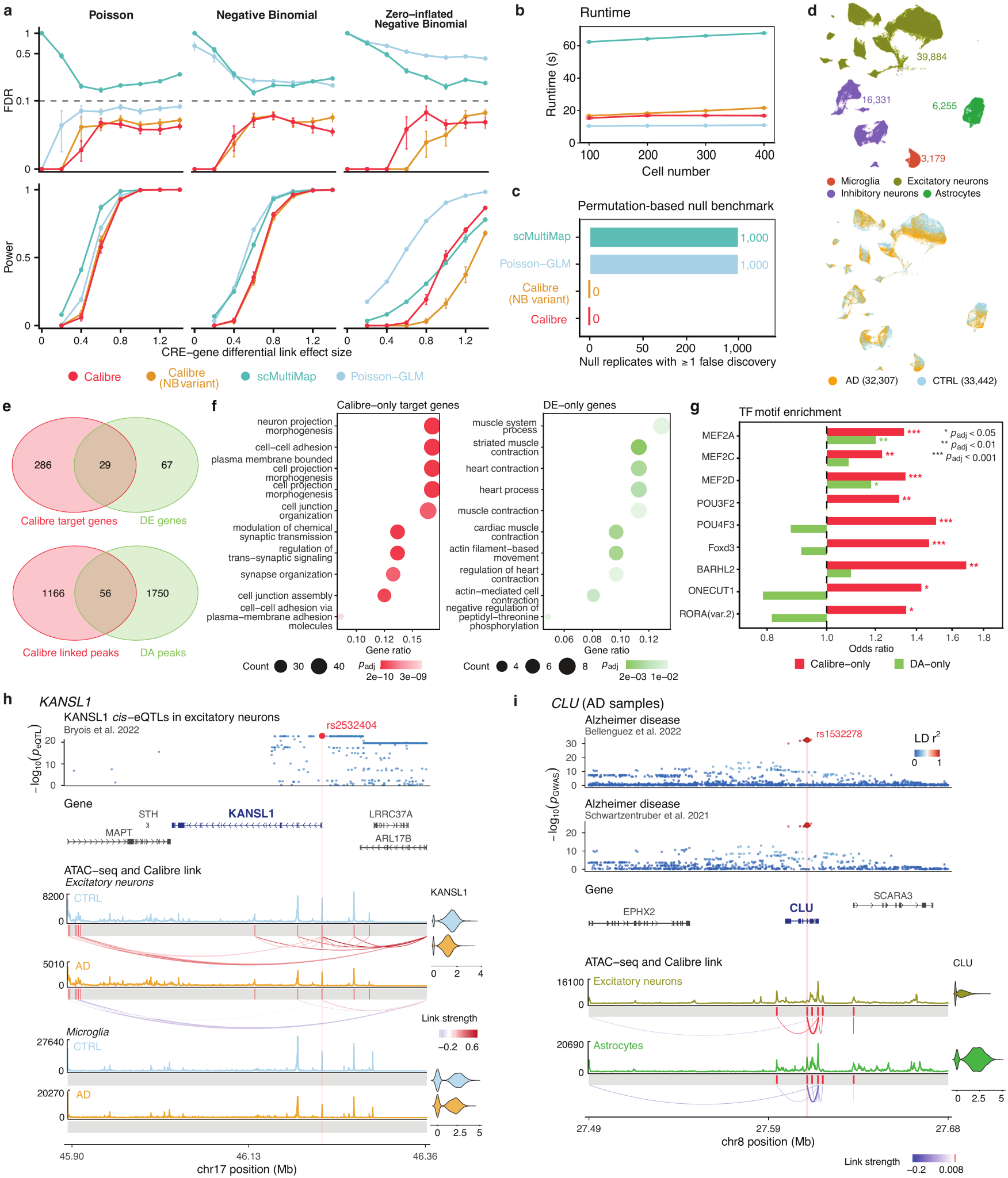
Calibre identifies differential regulatory links in Alzheimer’s disease. **(a)** FDR and power under Poisson, NB, and zero-inflated NB data-generating models for *n*_cell_ = 100 across a range of differential link effect sizes, averaged over 30 replicates. Error bars indicate standard errors across replicates. The dashed horizontal line indicates the target FDR level at 0.10. **(b)** Runtime of all methods across increasing cell numbers. **(c)** Permutation-based null benchmark using 1,000 null replicates generated by permuting group labels in a real scMultiome dataset. Bars show the number of replicates with at least one false discovery at an FDR threshold of 0.05. **(d)** UMAP visualization of the brain scMultiome dataset used for differential-link analysis, colored by cell types (top) and disease status (bottom). **(e)** Overlap of Calibre differential-link target genes with DE genes (top) and Calibre linked peaks with DA peaks (bottom) in excitatory neurons. **(f)** GO enrichment of Calibre-only differential-link target genes (left) and DE-only genes (right) in excitatory neurons. **(g)** TF motif enrichment in Calibre-only linked peaks compared with DA-only peaks. **(h)** Differential *KANSL1* regulatory links between AD and healthy controls in excitatory neurons, with microglia shown for comparison. The top panel shows *KANSL1* cis-eQTL associations in excitatory neurons, with rs2532404 highlighted. The middle panels show gene annotations, aggregated ATAC–seq accessibility, and Calibre differential links in excitatory neurons and microglia. Arc color indicates link strength. Violin plots show normalized *KANSL1* expression in AD and healthy-control cells. **(i)** Differential regulatory links between excitatory neurons and astrocytes at the *CLU* locus in AD samples. The top two panels are regional GWAS plots for AD, with rs1532278 highlighted. The remaining panels show gene annotations, aggregated ATAC–seq accessibility, and Calibre links in excitatory neurons and astrocytes. Arc color indicates link strength, and violin plots show normalized *CLU* expression in the two cell types.

Alzheimer’s disease (AD) is accompanied by widespread cell-type-specific transcriptional and epigenomic changes in the brain, yet how CRE–gene associations vary between disease conditions and among cell types remains incompletely understood [28, 53]. We therefore applied Calibre to a brain scMultiome dataset from AD patients and healthy controls [28], spanning four major brain cell types (Fig. 4d), to infer AD-associated differential CRE–gene links.

In excitatory neurons, target genes of Calibre-identified differential links showed substantially stronger enrichment for previously identified differentially expressed (DE) genes than those identified by scMultiMap (Calibre: OR=17.06, *p* = 5.44 *×* 10^*−*23^; scMultiMap: OR=1.55, *p* = 0.02). Calibre-linked peaks also showed more significant enrichment for previously identified differentially accessible (DA) peaks (Calibre: OR=1.25, *p* = 0.06; scMultiMap: OR=0.81, *p* = 0.99) [28]. Importantly, Calibre-identified differential links overlapped only partially with conventional DE and DA results (Fig. 4e), suggesting that differential-link inference may capture regulatory changes not reflected in expression or accessibility changes alone.

To investigate these additional findings, we examined the biological functions of genes and CREs uniquely identified by Calibre differential-link inference. At the gene level, Calibre-only target genes were enriched for neuronal and synaptic processes, including synapse organization, synaptic signaling, and neuron projection morphogenesis, whereas DE-only genes were enriched primarily for muscle- and contraction-related processes (Fig. 4f; Methods). The neuronal and synaptic processes identified by Calibre are consistent with established neuronal vulnerability and synaptic dysfunction in AD [54, 55]. At the CRE level, Calibre-only linked peaks showed stronger enrichment for neuronal TF motifs than DA-only peaks, particularly motifs associated with the MEF2 family (MEF2A, MEF2C, and MEF2D) and POU3F2 (Fig. 4g; Methods). These TFs have established roles in neuronal survival, synaptic regulation, and neuronal differentiation [56–59], and MEF2C has also been implicated in AD-related synaptic dysfunction and cognitive resilience [60, 61]. These results suggest that Calibre identifies biologically relevant differential regulatory links that complement conventional DE and DA analyses. In contrast, scMultiMap did not reveal comparable additional biological findings beyond those obtained from conventional DE and DA analyses (Supplementary Fig. S8).

We next examined differential CRE–gene links at the *KANSL1* locus (17q21.31). Previous analysis of the same dataset reported multiple *KANSL1* links detected specifically in healthy controls rather than AD samples [28]. Whereas these observations were based on within-condition link inference performed separately in AD and healthy controls, Calibre directly tested for differences in CRE–gene associations between the two conditions. Calibre identified multiple differential *KANSL1* links, many of which showed weaker associations in AD excitatory neurons. Among these, Calibre identified a differential link involving a promoter-proximal CRE containing *KANSL1*’s cis-eQTL rs2532404, with a substantially weaker estimated association in AD than in healthy controls (*Ê*_CTRL_ = 0.211; *Ê*_AD_ = 0.019; Calibre *q* = 0; Fig. 4h). No significant differential *KANSL1* link was detected in microglia. Independent functional studies using massively parallel reporter assays (MPRA) and CRISPRi/CROP-seq demonstrated that the rs2532404-containing region regulates *KANSL1* expression in human iPSC-derived neurons but not microglia [62]. These experiments support the regulatory activity of this CRE in neurons, while Calibre further identified a change in its association with *KANSL1* between AD and healthy controls within excitatory neurons.

We also examined differential CRE–gene links between cell types. Specifically, we compared excitatory neurons and astrocytes in AD samples, focusing on the *CLU* locus (8p21.1), which harbors the AD-associated variant rs1532278. Calibre identified a differential link between an rs1532278-containing CRE and *CLU*, with a near-zero estimated association in excitatory neurons (*Ê*_exc_ = 0.008) and a negative association in astrocytes (*Ê*_astro_ = *−*0.15; Fig. 4i). Independent CRISPR/Cas9-based experiments using isogenic cells demonstrated that the rs1532278-T allele increases *CLU* expression in excitatory neurons but not in astrocytes [63], supporting cell-type-dependent regulation at this locus. The same study further showed that neuronal *CLU* influences neuron-to-astrocyte lipid transfer and astrocytic metabolic responses [63], providing additional functional context for the cell-type-dependent CRE–gene link identified by Calibre.

Together, these results illustrate how between-context inference can reveal disease-associated and cell-type-dependent differences in CRE–gene associations that cannot be directly assessed through within-context inference.

### 2.5 Calibre reveals dynamic CRE–gene links during hematopoietic differentiation

We next evaluated Calibre for dynamic CRE–gene link inference, which tests whether CRE–gene association strengths vary along pseudotime. To our knowledge, Calibre is the first method to provide FDR-calibrated inference of such dynamic links from scMultiome data. We designed simulations with linear, quadratic, and spline patterns of CRE–gene link strengths along pseudotime (Supplementary Fig. S9). These simulations were designed to have zero marginal CRE–gene associations despite varying associations along pseudotime, making the dynamic links undetectable by methods that assume constant CRE–gene link strengths (Supplementary Methods S1.3).

We refer to Calibre’s pseudotime-varying model as *dynamic Calibre* and its counterpart that assumes constant CRE–gene link strengths as *non-dynamic Calibre*. Both use the same synthetic-null FDR calibration framework. We also evaluated a standard dynamic Poisson GLM, which uses the same pseudotime-varying regression model as dynamic Calibre but relies on conventional model-based inference without synthetic-null calibration.

Across simulations under Poisson, NB, and zero-inflated NB GLMs for data generation, both the Poisson and NB variants of dynamic Calibre maintained reliable FDR control, with power increasing as dynamic-link effect sizes increased (Fig. 5a). This performance was consistent across different cell numbers and dynamic-link patterns (Supplementary Fig. S10 and Supplementary Fig. S11). In contrast, the standard dynamic Poisson GLM (without Calibre’s synthetic-null calibration) exhibited substantial FDR inflation under model misspecification, whereas non-dynamic Calibre had no power to detect these dynamic links, as expected from the simulation designs with zero marginal CRE–gene associations.

**Fig. 5:**
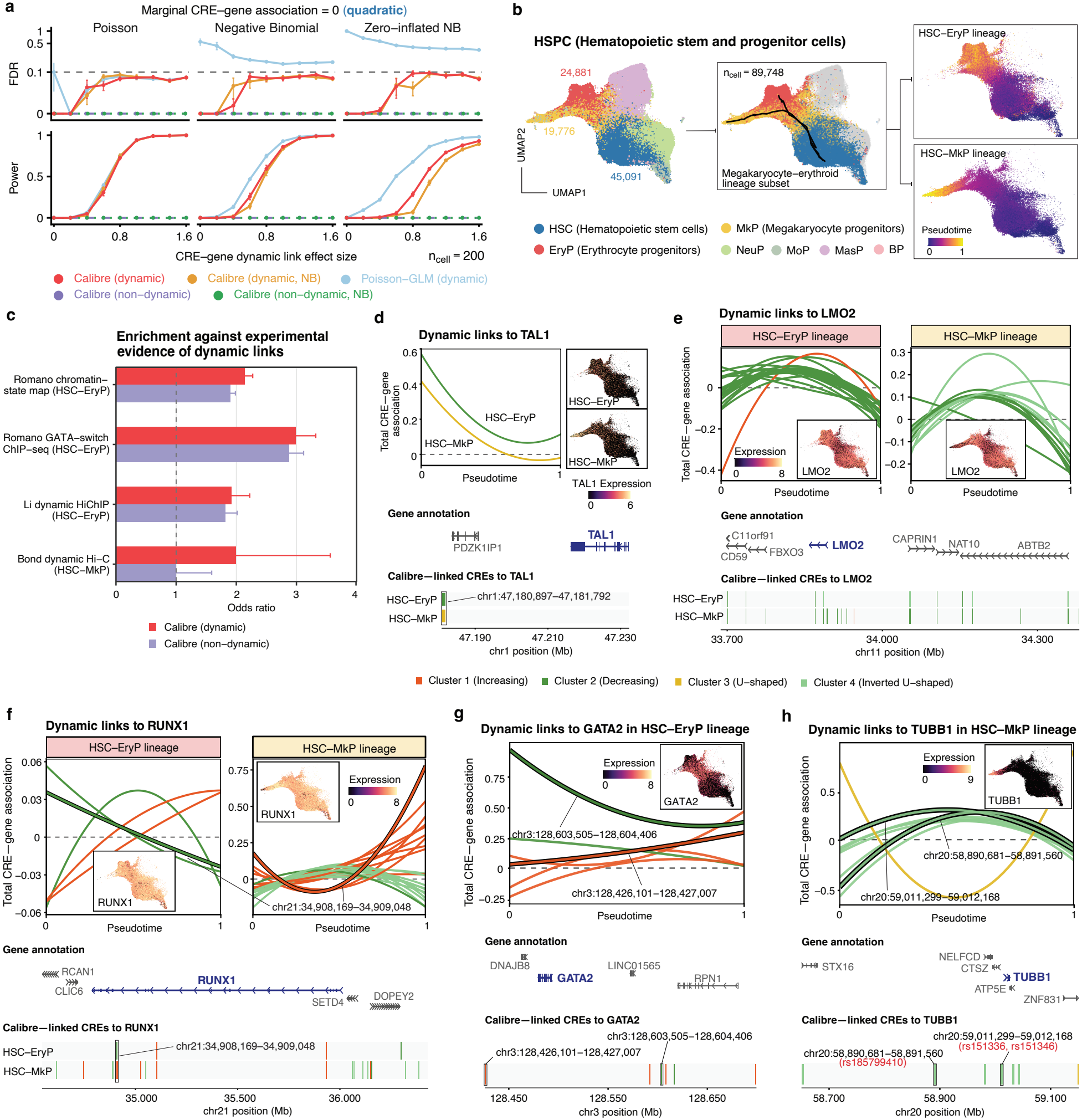
Calibre reveals dynamic CRE–gene links during hematopoietic differentiation. **(a)** FDR and power of dynamic and non-dynamic inference methods under Poisson, NB, and zero-inflated NB data-generating models with quadratic dynamic-link patterns, for *n*_cell_ = 200 across a range of dynamic link effect sizes, averaged over 30 replicates. Error bars indicate standard errors across replicates. The dashed horizontal line indicates the target FDR level of 0.1. **(b)** UMAP visualization of HSPCs, highlighting the megakaryocyte–erythroid lineage subset (89,748 cells) and two differentiation trajectories from hematopoietic stem cells (HSCs) toward erythroid progenitors (EryPs) and megakaryocyte progenitors (MkPs), colored by pseudotime. **(c)** Enrichment of CRE–gene links identified by Calibre (dynamic) and Calibre (non-dynamic) against independent experimental evidence of dynamic regulatory changes. Bars show enrichment odds ratios, and error bars indicate 95% confidence intervals. **(d**,**e**,**f)** Significant dynamic CRE–gene links identified by Calibre for *TAL1, LMO2* and *RUNX1* along the HSC–EryP and HSC–MkP trajectories. **(g)** Significant dynamic CRE–*GATA2* links identified by Calibre along the HSC–EryP trajectory, highlighting two links with opposing temporal trends. **(h)** Significant dynamic CRE–*TUBB1* links identified by Calibre along the HSC–MkP trajectory, highlighting two CREs containing fine-mapped platelet-count variants. In **(d–h)**, curves show the estimated total CRE–gene associations *Ê*_*jk*_(*t*) along pseudotime (Methods), colored by dynamic-pattern clusters (see Supplementary Fig. S12); UMAP insets show normalized gene expression. Gene annotations and genomic positions of Calibre-linked CREs are shown below the corresponding plots.

We then applied Calibre to a human hematopoietic stem and progenitor cell (HSPC) scMultiome dataset [64] to investigate CRE–gene link dynamics during hematopoietic differentiation. We focused on a subset of 89,748 cells spanning the megakaryocyte–erythroid lineages and reconstructed two differentiation trajectories originating from hematopoietic stem cells (HSCs): HSC to erythroid progenitors (HSC–EryP) and HSC to megakaryocyte progenitors (HSC–MkP; Fig. 5b and Supplementary Table S2). Calibre was applied separately to each trajectory to identify CRE–gene links whose strengths varied significantly along pseudotime. At an FDR cutoff of 0.1, Calibre identified 16,006 significant dynamic links among 227,701 tested CRE–gene pairs (7.0%) along HSC–EryP and 20,765 among 233,322 tested pairs (8.9%) along HSC–MkP.

To assess the biological relevance of these dynamic links, we compared them with independent experimental evidence of regulatory changes during hematopoietic differentiation (Methods). For HSC–EryP, we evaluated enrichment against chromatin-state changes and GATA-factor switching identified during erythroid differentiation [65], as well as dynamic chromatin interactions measured by HiChIP [66]. For HSC–MkP, we evaluated enrichment against dynamic Hi-C interactions during megakaryocytic differentiation [67]. Across all four experimental reference datasets, Calibre-identified dynamic links showed stronger enrichment than links identified by non-dynamic Calibre (Fig. 5c), supporting the biological relevance of modeling pseudotime-dependent CRE–gene associations.

We next characterized the dynamic patterns of significant CRE–gene associations along the two trajectories. Clustering of standardized dynamic associations revealed increasing, decreasing, U-shaped, and inverted-U-shaped patterns (Supplementary Fig. S12; Methods). Along HSC–EryP, most dynamic links exhibited increasing associations (69.1%), while the remaining links showed decreasing patterns (30.9%). In contrast, HSC–MkP exhibited more diverse patterns, including increasing (25.7%), decreasing (33.9%), U-shaped (9.2%), and inverted-U-shaped (31.1%) patterns. These results suggest distinct patterns of CRE–gene association dynamics during erythroid and megakaryocytic differentiation.

To further investigate lineage-specific regulatory dynamics, we examined whether shared CRE–gene links followed similar or divergent patterns along the two differentiation trajectories. We focused on links involving *TAL1, LMO2*, and *RUNX1*, which encode three members of a hematopoietic TF heptad involved in erythroid and megakaryocytic differentiation [68]. Shared links involving *TAL1* and *LMO2* exhibited highly concordant dynamic patterns between the two trajectories, whereas shared links involving *RUNX1* showed divergent patterns.

For *TAL1*, Calibre identified a shared CRE–gene link (CRE: chr1:47,180,897–47,181,792) whose link strength decreased along both trajectories, with high concordance (correlation *r* = 0.995; Fig. 5d). Similarly, Calibre identified 12 shared dynamic CRE–gene links involving *LMO2*, which exhibited highly concordant temporal patterns between the two trajectories (median correlation *r* = 0.989; Fig. 5e). Independent experimental evidence supported several of these findings. Along HSC–EryP, the *TAL1* link and three *LMO2* links were supported by GATA1 HiChIP during erythroid differentiation [66] and PCHi-C in primary erythroblasts [32], with additional functional evidence from CRISPRi perturbation in K562 cells [13]. Along HSC–MkP, 11 of the 12 LMO2-linked CREs overlapped H3K27ac HiChIP anchors in megakaryocyte–erythroid progenitors (MEPs) [69], providing complementary evidence of their regulatory relevance.

In contrast, links involving *RUNX1* exhibited divergent regulatory dynamics between the erythroid and megakaryocytic trajectories. Calibre identified 5 and 21 significant dynamic *RUNX1* links along HSC–EryP and HSC–MkP, respectively. Among these, a shared CRE–*RUNX1* link (CRE: chr21:34,908,169–34,909,048) exhibited opposing temporal trends, decreasing along HSC–EryP but increasing along HSC–MkP (correlation *r* = *−*0.714; Fig. 5f). These divergent patterns are biologically intriguing given the established role of RUNX1 in promoting megakaryocytic differentiation while repressing erythroid differentiation [70, 71]. Independent GATA1 HiChIP data further supported the dynamic behavior of this link during erythroid differentiation [66]: chromatin contact strength decreased from Day 5 to Day 12 (logFC = *−*2.325, FDR = 3.63*×*10^*−*6^), consistent with the decreasing CRE–gene association inferred by Calibre along HSC–EryP.

Finally, we investigated within-trajectory regulatory dynamics at two representative gene loci. Along HSC–EryP, Calibre identified six significant dynamic links involving *GATA2*, including two with opposing temporal trends (Fig. 5g). The decreasing link (CRE: chr3:128,603,505–128,604,406) involved a previously characterized distal *GATA2* enhancer whose deletion reduces *Gata2* expression and impairs erythroid differentiation in mice [72]. In contrast, the increasing link (CRE: chr3:128,426,101–128,427,007) was supported by PCHi-C interactions with the *GATA2* promoter in primary erythroblasts [32]. These findings highlight that different CREs linked to *GATA2* can exhibit opposing temporal patterns during erythroid differentiation.

Along HSC–MkP, we examined *TUBB1*, which plays an essential role in platelet production by megakaryocytes [73]. Calibre identified eight significant dynamic links involving *TUBB1*. Interestingly, while *TUBB1* expression increased along pseudotime, seven of these links exhibited inverted-U-shaped patterns, with their link strengths first increasing and then decreasing (Fig. 5h). Two representative linked CREs (chr20:58,890,681–58,891,560 and chr20:59,011,299–59,012,168) contained variants fine-mapped for platelet count in UK Biobank [36], a trait closely related to megakaryocyte function [74]. The first CRE contained rs185799410 with high PIP (SuSiE PIP = 0.974; FINEMAP PIP = 0.996). The second CRE contained rs151336 (SuSiE PIP = 0.631) and rs151346 (FINEMAP PIP = 0.399) (Supplementary Fig. S13). These findings illustrate how dynamic CRE–gene link inference can complement genetic fine-mapping by connecting trait-associated noncoding variants to candidate target genes while characterizing how their CRE–gene associations vary with cellular state during differentiation.

## 3 Discussion

Calibre provides a unified statistical framework for FDR-calibrated inference of context-dependent CRE–gene links from scMultiome data. It supports three inference tasks from two complementary perspectives: within-context inference (cell-type-specific link inference) and between-context inference (differential and dynamic link inference). All three inference tasks share a unified GLM-based modeling and FDR calibration framework. The modeling framework characterizes CRE–gene associations as functions of biological context while accommodating diverse experimental designs through adjustment for user-specified covariates. A key statistical innovation of Calibre lies in its FDR calibration framework. Rather than relying on theoretical *p*-values from the fitted GLMs, Calibre generates synthetic null data by removing the fitted effect of interest and resampling standardized Pearson residuals. It then directly calibrates discovery thresholds for FDR control using the original and synthetic null test statistics. More broadly, Calibre separates calibration from estimation, retaining the interpretability and flexibility of GLMs while reducing reliance on their theoretical null distributions for statistical inference. Across extensive benchmarks, Calibre demonstrated reliable FDR control and high power, even under the evaluated settings of model misspecification, while avoiding the computational cost of repeated bootstrap-based *p*-value calculations.

The three inference tasks supported by Calibre offer complementary insights into context-dependent gene regulation. Cell-type-specific link inference facilitates the interpretation of noncoding genetic variation by linking disease-associated variants to candidate target genes in relevant cell types. Differential link inference identifies changes in CRE–gene associations between biological conditions or cell types. As demonstrated in our Alzheimer’s disease analysis, such changes can reveal disease-associated regulatory alterations beyond conventional differential expression and chromatin accessibility analyses. Dynamic link inference further extends the analysis to continuous biological contexts, revealing diverse regulatory patterns along cellular trajectories and characterizing lineage-specific regulatory dynamics. Together, these findings highlight the importance of studying CRE–gene links in a context-dependent manner.

Several limitations and open questions warrant further investigation. First, although Calibre maintained reliable FDR control under the model misspecification settings considered here, the robustness of its synthetic-null calibration depends on whether residual resampling adequately preserves the underlying residual variation. This may become more challenging when residual distributions vary across biological contexts or among cells within a given context. Future work could investigate how such residual heterogeneity affects FDR control and compare Calibre with robust inference procedures, including generalized score tests [75, 76] and Wald tests using robust variance estimates [77]. Second, multiple CREs may jointly regulate the same gene and exhibit correlated, redundant, or interacting regulatory effects [78–80]. While Calibre currently tests each candidate CRE–gene pair separately, future extensions could jointly model multiple CREs to distinguish their regulatory contributions and characterize how these contributions vary with biological context. Third, dynamic link inference in Calibre treats inferred pseudotime as fixed and does not account for uncertainty in trajectory inference. Future extensions could incorporate such uncertainty into the statistical inference of dynamic CRE–gene links.

With advances in single-cell multiomic technologies and the growing scale and diversity of available datasets, new opportunities are emerging for understanding context-dependent gene regulation. Beyond paired chromatin accessibility and gene expression, emerging assays jointly profile transcription with histone modifications, DNA methylation, or other epigenomic features in the same cells [81–83], offering opportunities to characterize context-dependent associations between gene expression and other epigenomic features. Population-scale scMultiome studies now profile millions of cells across large numbers of individuals [84, 85], enabling the study of interindividual variation in CRE–gene regulation while introducing statistical challenges arising from within-donor dependence and between-donor heterogeneity. Extending Calibre to generalized linear mixed models could help address these challenges. Meanwhile, spatial multiomic technologies preserve tissue context while jointly measuring chromatin accessibility or histone modifications together with gene expression [86, 87], opening opportunities to investigate how CRE–gene associations vary across tissue regions and cellular neighborhoods. These developments underscore the need for computational methods to study context-dependent gene regulation across diverse molecular modalities, biological contexts, and experimental designs.

## 4 Methods

### 4.1 A unified modeling framework for context-dependent CRE–gene link inference

Calibre uses a unified generalized linear model (GLM) framework for CRE–gene link inference within and between biological contexts. We first introduce the general model and then describe its specifications for three representative inference tasks: cell-type-specific, differential, and dynamic CRE–gene link inference.

#### Mathematical notation

Let **X** = [*X*_*ij*_] *∈ {*0, 1*}*^*n×p*^ denote the binarized chromatin accessibility matrix and 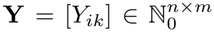 the RNA unique molecular identifier (UMI) count matrix from scMultiome data, where *n* is the number of cells included in the analysis, *p* is the number of ATAC-seq peaks as candidate CREs, and *m* is the number of genes. Here, *X*_*ij*_ indicates the accessibility of CRE *j* in cell *i*, and *Y*_*ik*_ denotes the UMI count of gene *k* in cell *i*. Let *c*_*i*_ denote the biological context of cell *i*, representing its cell type, biological condition, or cellular state, depending on the inference task. Specifically,

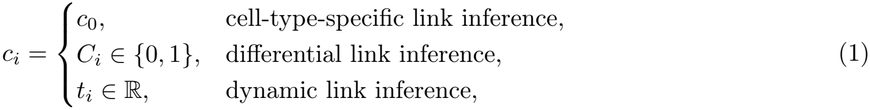

where *c*_0_ denotes the label of the cell type under analysis (with each cell type analyzed separately), *C*_*i*_ indicates the group membership of cell *i* (two biological conditions or two cell types), and *t*_*i*_ denotes the inferred pseudotime of cell *i* along a specified cellular trajectory. Let **z**_*i*_ *∈* ℝ^*d*^ denote a vector of *d* user-specified technical and biological covariates for cell *i*, reflecting the experimental design, such as library size, batch, donor, sex, and age.

#### General model formulation

For each candidate CRE–gene pair (*j, k*), Calibre models gene expression conditional on CRE accessibility, biological context, and covariates using a Poisson or NB GLM:

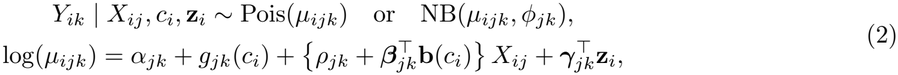

where *µ*_*ijk*_ = E(*Y*_*ik*_ | *X*_*ij*_, *c*_*i*_, **z**_*i*_) is the conditional mean expression of gene *k* in cell *i, ϕ*_*jk*_ is the NB dispersion parameter, *α*_*jk*_ is the intercept, *g*_*jk*_(*c*_*i*_) captures context-dependent variation in baseline gene expression, and ***γ***_*jk*_ represents the effects of additional technical and biological covariates included for adjustment. The term

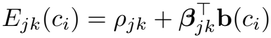

represents the CRE–gene association at the biological context *c*_*i*_ of cell *i*, where *ρ*_*jk*_ is the context-independent component of the CRE–gene association, **b**(*c*_*i*_) *∈* ℝ^*L*^ is a basis vector encoding the biological context, with its form and dimension *L* depending on the inference task, and ***β***_*jk*_ *∈* ℝ^*L*^ is the corresponding vector of coefficients of interest. Under this model, exp*{E*_*jk*_(*c*_*i*_)*}* is the ratio of expected UMI counts of gene *k* between cells with accessible and inaccessible CRE *j*, conditional on biological context *c*_*i*_ and covariates **z**_*i*_.

The interpretation of ***β***_*jk*_ depends on the specification of **b**(*c*_*i*_). For cell-type-specific inference, **b**(*c*_*i*_) = 1, so ***β***_*jk*_ represents the CRE–gene association within a given cell type. For differential and dynamic inference, **b**(*c*_*i*_) encodes biological context, so ***β***_*jk*_ represents the interaction coefficients between CRE accessibility and biological context, characterizing how the association varies with context. Accordingly, Calibre formulates all three inference tasks through a unified hypothesis test:

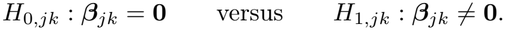

#### Model specifications for the three inference tasks

Calibre specifies the general model according to the form of the biological context in each inference task, as detailed below and summarized in Supplementary Table S1.

##### Cell-type-specific CRE–gene link inference

For cell-type-specific inference, Calibre analyzes each cell type separately to identify CRE–gene links within that cell type. Here, the biological context is a fixed cell type (*c*_*i*_ = *c*_0_ for all cells under analysis), and Calibre specifies

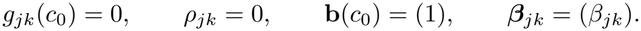

The general model in Eq. (2) then reduces to

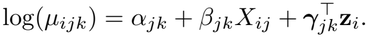

The CRE–gene association is therefore *E*_*jk*_(*c*_0_) = *β*_*jk*_, where *β*_*jk*_ represents the association between CRE *j* accessibility and gene *k* expression within the given cell type. Calibre identifies significant cell-type-specific CRE–gene links by testing *H*_0,*jk*_ : *β*_*jk*_ = 0.

##### Differential CRE–gene link inference

For differential inference, Calibre analyzes cells from two groups (e.g., two biological conditions within a cell type or two cell types under a given biological condition) to identify CRE–gene links whose associations differ between the groups. Here, the biological context is encoded by a binary indicator of group membership (*c*_*i*_ = *C*_*i*_ *∈ {*0, 1*}*), and Calibre specifies

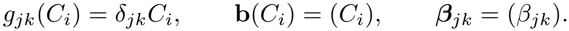

The GLM in Eq. (2) then becomes

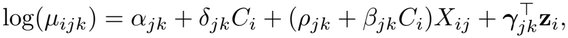

where *δ*_*jk*_ represents the group main effect on baseline gene expression, *ρ*_*jk*_ represents the baseline CRE–gene association, and *β*_*jk*_ is the interaction coefficient between CRE accessibility and group membership, representing the difference in CRE–gene association between the two groups. The CRE–gene association is therefore *E*_*jk*_(0) = *ρ*_*jk*_ in the reference group (*C*_*i*_ = 0) and *E*_*jk*_(1) = *ρ*_*jk*_ + *β*_*jk*_ in the comparison group (*C*_*i*_ = 1). Calibre identifies significant differential CRE–gene links between the two groups by testing *H*_0,*jk*_ : *β*_*jk*_ = 0.

##### Dynamic CRE–gene link inference

For dynamic inference, Calibre analyzes cells along a specified cellular trajectory to identify CRE–gene links whose associations vary along the trajectory. We assume that cell-level pseudotime has been inferred from scRNA-seq data using an existing trajectory inference method, such as Slingshot [88] or Monocle 3 [89], and treat the inferred pseudotime as fixed in the subsequent analysis. Here, the biological context is represented by continuous pseudotime (*c*_*i*_ = *t*_*i*_ *∈* ℝ), which encodes cellular state along the trajectory.

Calibre allows both the baseline gene expression component 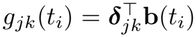 and the CRE–gene association 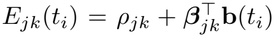 to vary with pseudotime, where ***δ***_*jk*_ *∈* ℝ^*L*^ is the vector of coefficients for the pseudotime main effects. Both components share the same basis vector **b**(*t*_*i*_). By default, Calibre uses quadratic basis functions, which are generally sufficient to capture common dynamic patterns, including both monotonic and non-monotonic changes (consistent with previous studies of dynamic eQTLs [90–92]). To accommodate more complex dynamic patterns, Calibre also supports thin-plate regression splines. Accordingly, the basis vector is specified as

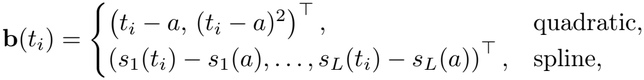

where *a* is the mean pseudotime of the analyzed trajectory, *s*_1_(*t*), … , *s*_*L*_(*t*) are thin-plate regression spline basis functions, and *L* is the basis dimension (*L* = 2 for the quadratic model). In both formulations, the basis functions are centered at *a* such that **b**(*a*) = **0**. In rare cases, quadratic functions may be insufficient to capture complex dynamics along pseudotime. As a practical safeguard, Calibre refits individual CRE–gene pairs exhibiting poor quadratic model fit using the more flexible spline model (Supplementary Methods S1.2).

With these specifications, the GLM in Eq. (2) becomes

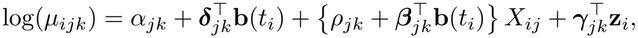

where *ρ*_*jk*_ represents the CRE–gene association at the mean pseudotime *a*, and ***β***_*jk*_ is the vector of interaction coefficients between CRE accessibility and pseudotime, characterizing how the association varies with pseudotime. Calibre identifies significant dynamic CRE–gene links by testing *H*_0,*jk*_ : ***β***_*jk*_ = **0**, which corresponds to jointly testing *β*_1,*jk*_ = *β*_2,*jk*_ = 0 under the quadratic model.

#### Practical modeling choices

We make three practical modeling choices. First, candidate CRE–gene pairs are restricted to peaks within 500 kb of the gene body, with both the peak and gene detected in at least 5% of cells, consistent with previous studies [23]. Second, we use binarized chromatin accessibility to accommodate scATAC-seq data sparsity [93, 94], consistent with previous benchmarking results [95] and SCENT [23]. Third, we model RNA counts using Poisson or NB GLMs [96, 97], which allow adjustment for user-specified covariates **z**_*i*_, such as library size, batch, sex, age, and disease status. We use Poisson by default because the Poisson and NB variants showed comparable statistical performance in our evaluations (Fig. 2a,b), while Poisson was faster (Supplementary Fig. S2).

### 4.2 A unified FDR calibration framework for CRE–gene link inference

Conventional GLM-based inference often relies on theoretical *p*-values, which can be sensitive to model misspecification (Fig. 2a, Fig. 4a, and Fig. 5a). Bootstrap-based *p*-values provide an alternative [23], but are computationally expensive for genome-wide link inference (Supplementary Fig. S2). Calibre instead adopts the synthetic-null calibration framework Nullstrap [98, 99] to directly calibrate the discovery threshold without relying on pairwise CRE–gene *p*-values, aiming to improve robustness to model misspecification while remaining computationally efficient.

Building on the general GLM formulation and hypothesis test above, Calibre applies the same FDR calibration framework to all three inference tasks. The framework consists of three steps: (1) generating synthetic null data by removing the fitted effect of interest corresponding to ***β***_*jk*_ and resampling standardized residuals; (2) computing task-specific test statistics from the original and synthetic null data in parallel; and (3) calibrating the discovery threshold for FDR control using the original and synthetic null test statistics. Below, we describe the FDR calibration framework using the default Poisson GLM; the NB formulation (Calibre-NB) is detailed in Supplementary Methods S1.1.

#### (1) Synthetic null data generation

For each candidate CRE–gene pair (*j, k*), Calibre first fits the GLM in Eq. (2), specified for the corresponding inference task, to the original data (*Y*_*ik*_, *X*_*ij*_, *c*_*i*_, **z**_*i*_) and obtains the fitted mean 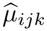 and the corresponding parameter estimates. Calibre then computes standardized Pearson residuals from the fitted GLM [100]. Let 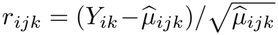 denote the Pearson residual, and let *h*_*ijk*_ = [**H**_*jk*_]_*ii*_ denote the corresponding leverage, where 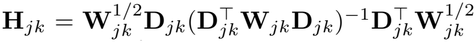. Here, **D**_*jk*_ is the design matrix of the GLM specified for the corresponding inference task, and 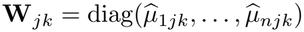 The standardized Pearson residual is then defined by adjusting for leverage:

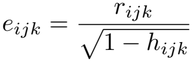

To generate synthetic null data under the null hypothesis *H*_0,*jk*_ : ***β***_*jk*_ = **0**, Calibre removes the fitted effect of interest by setting 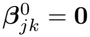 while retaining all other fitted effects. This yields the null mean

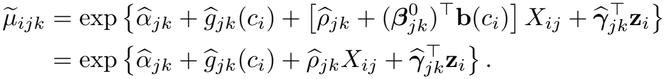

For cell-type-specific link inference, this construction removes the fitted CRE–gene association; for differential link inference, it removes the fitted difference in CRE–gene association between the two groups; and for dynamic link inference, it removes the fitted pseudotime-dependent component of the CRE–gene association. In all three cases, the remaining fitted effects are retained. Thus, Calibre removes the fitted main effect of CRE accessibility for within-context inference and the fitted interaction effects between CRE accessibility and biological context for between-context inference, while retaining all other fitted effects.

The standardized Pearson residuals *e*_*ijk*_ are then resampled with replacement across cells to obtain 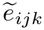. For each candidate CRE–gene pair (*j, k*), the synthetic null response for cell *i* is constructed as

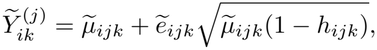

rounded to the nearest non-negative integer.

This semi-parametric construction combines the parametric mean structure of the GLM with nonparametric resampling of empirical residual variation. By removing the fitted effect of interest from the mean structure while retaining other fitted effects and resampled residual variation, Calibre constructs a synthetic null reference for calibrating CRE–gene link test statistics across all three inference tasks.

#### (2) Computation of test statistics

For each CRE–gene pair (*j, k*), Calibre applies the same testing procedure to the original data (*Y*_*ik*_, *X*_*ij*_, *c*_*i*_, **z**_*i*_) and synthetic null data 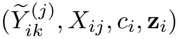 in parallel, yielding the original test statistic 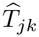 and synthetic null test statistic 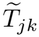. The choice of test statistic depends on the inference task and the corresponding model specification, as summarized in Supplementary Table S1.

For cell-type-specific and differential link inference, where ***β***_*jk*_ = (*β*_*jk*_) is one-dimensional (*L* = 1), Calibre uses the Wald *z*-statistics:

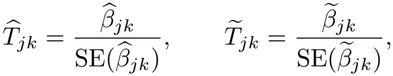

where 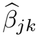 and 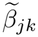 are the estimates of the coefficient of interest from the original and synthetic null data, respectively.

For dynamic link inference under the default quadratic model (*L* = 2), Calibre uses the joint Wald *χ*^2^ statistics to test the two interaction coefficients simultaneously:

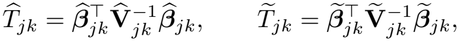

where 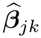 and 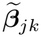 are the estimated coefficient vectors from the original and synthetic null data, respectively, and 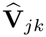 and 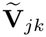 are their corresponding estimated covariance matrices. For the alternative spline model, Calibre uses the approximate *χ*^2^ statistic for the smooth interaction term between CRE accessibility and pseudotime, as reported by `mgcv::summary.gam` in R, to test *H*_0,*jk*_ : ***β***_*jk*_ = **0**.

Across all three inference tasks, larger absolute values of the test statistics indicate stronger evidence against the null hypothesis. Regardless of the choice of test statistic, Calibre applies the same FDR calibration procedure described below, which relies on the empirical comparison of the original and synthetic null test statistics rather than their theoretical null distributions.

#### (3) FDR calibration

For each analysis, Calibre uses the two sets of test statistics across candidate CRE–gene pairs to estimate the false discovery proportion (FDP) at a threshold *t*:

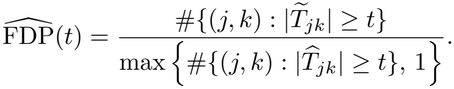

The numerator estimates the number of false discoveries using the synthetic null test statistics, while the denominator is the number of discoveries in the original data, bounded below by one.

For a target FDR level *q ∈* (0, 1), Calibre selects the smallest admissible threshold at which the estimated FDP does not exceed *q*. Let

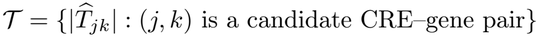

denote the set of candidate thresholds. The selected CRE–gene links are

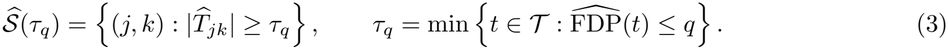

If no candidate threshold satisfies the FDP criterion, no CRE–gene links are selected. Equivalently, for each candidate CRE–gene pair (*j, k*), the Calibre *q*-value is defined as

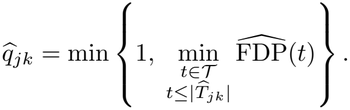

This *q*-value represents the minimum estimated FDP over all thresholds at which the pair is selected, capped at one. A *q*-value of zero indicates that no synthetic null test statistic is at least as extreme as the observed test statistic; it does not imply that the true FDP is zero. For a user-specified FDR level *q ∈* (0, 1), CRE–gene pairs with 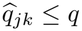 are selected as significant links, equivalent to the threshold-based selection in Eq. (3).

The Calibre algorithm is summarized in Supplementary Algorithm S1. The alternative Calibre-NB formulation is detailed in Supplementary Methods S1.1.

### 4.3 Data preprocessing of scMultiome datasets

We analyzed 12 publicly available scMultiome datasets with paired gene expression (scRNA-seq) and chromatin accessibility (scATAC-seq) measurements from the same cells (Data availability; Supplementary Table S2). The downloaded RNA and ATAC count matrices and available fragment files were processed using Seurat (version 5.4.0) [101] and Signac (version 1.16.0) [21]. For datasets with post-QC data available from the original studies, we used the released data for downstream analyses. For the remaining datasets, we performed cell-level quality control based on four metrics: RNA counts, ATAC counts, nucleosome signal, and transcription start site (TSS) enrichment. Dataset-specific QC thresholds were determined based on the distributions of these metrics (Supplementary Table S3). Only cells that passed QC for both RNA and ATAC modalities were retained. When fragment files were available and peak calling was required, we used MACS2 (version 2.2.9.1) to identify open chromatin regions (peaks) from the post-QC ATAC-seq data and construct the corresponding peak count matrices.

We normalized and scaled gene expression counts using the `NormalizeData` and `ScaleData` functions in Seurat, respectively, and performed batch correction using Harmony (version 1.2.4) [102] where applicable. We visualized cells in two-dimensional uniform manifold approximation and projection (UMAP) embeddings generated from the first 30 resulting principal components (Fig. 2c and Fig. 5b). For cell-type annotation, we adopted the cell-type labels provided by the original studies where available and grouped them into broader cell-type categories. For pseudotime inference in the HSPC dataset, we applied Slingshot (version 2.6.0) [88] to reconstruct two differentiation trajectories, with HSC as the starting cluster and EryP and MkP as the terminal clusters. Trajectories were inferred using a balanced random subset of 3,000 cells per cell type, and the inferred pseudotimes were subsequently projected onto all selected cells. Pseudotime was rescaled to [0, 1] within each trajectory.

### 4.4 Evaluation with promoter capture Hi-C data

We used promoter capture Hi-C (PCHi-C) data from human primary hematopoietic cell types [32] as an orthogonal evaluation for CRE–gene links in the six immune-related scMultiome datasets (arthritis, BMMC, PBMC, Dogma-seq (control), Dogma-seq (stimulated), and SHARE-seq). The T-cell, B-cell, and myeloid populations in each scMultiome dataset were matched to their corresponding PCHi-C reference maps for cell-type-matched evaluation.

A common analysis universe was defined using CRE–gene pairs tested by Calibre, and competing methods were restricted to the same set of pairs within each dataset and cell type. PCHi-C interactions with CHiCAGO scores *≥* 5 were retained as the reference set (CHiCAGO scores quantify statistical evidence for chromatin interactions above background, with the cutoff of 5 following [32]). A CRE–gene pair was classified as PCHi-C-positive if the CRE overlapped the other-end fragment of a retained PCHi-C interaction and the gene corresponded to the bait fragment of the same interaction; all other pairs in the common analysis universe were classified as PCHi-C-negative. Genomic coordinates were harmonized to hg38 before overlap testing.

We compared Calibre, scMultiMap, and Signac across the six immune-related scMultiome datasets. Significant CRE–gene pairs identified by each method were defined at FDR cutoffs of 0.05, 0.10, 0.15, and 0.20. At the cell-type level, CRE–gene pairs were classified by method significance status (significant or nonsignificant) and cell-type-matched PCHi-C status (positive or negative), yielding a 2 *×* 2 contingency table for each cell type. A one-sided Fisher exact test was performed separately for each cell type to assess enrichment of PCHi-C-positive pairs among significant CRE–gene links. At the dataset level, the four counts from these cell-type-specific contingency tables were summed across cell types within each dataset, and a one-sided Fisher exact test was performed on the aggregated table. The resulting Fisher exact *p*-values were used to quantify enrichment significance at both levels.

### 4.5 Evaluation with eQTL data

We used fine-mapped eQTL data as an orthogonal evaluation for CRE–gene links across the scMultiome datasets. Cell-type-specific eQTLs from OneK1K [33] were used for the six immune-related datasets, whereas tissue-specific eQTLs from GTEx [34] were used for the remaining tissue datasets. We retained fine-mapped eQTLs with posterior inclusion probability (PIP) *≥* 0.2, based on publicly available fine-mapping results from SuSiE [103] for OneK1K and CAVIAR [104] for GTEx.

A common analysis universe was defined using all CRE–gene pairs tested by Calibre, and all competing methods were restricted to the same set of pairs within each dataset and cell type. A CRE–gene pair was classified as eQTL-positive if the CRE overlapped at least one retained fine-mapped eQTL variant and the gene in the pair matched the corresponding eQTL target gene; all other pairs in the common analysis universe were classified as eQTL-negative.

We compared Calibre, scMultiMap, and Signac across the scMultiome datasets. Significant CRE–gene pairs identified by each method were defined at FDR cutoffs of 0.05, 0.10, 0.15, and 0.20. For the six immune-related datasets evaluated with OneK1K, evaluation was performed in a cell-type-specific manner: within each dataset, a 2 *×* 2 contingency table was constructed separately for each cell type by cross-classifying pairs according to method significance status (significant or nonsignificant) and eQTL status (positive or negative), and the four cell-type-specific counts were then summed across cell types. For the remaining tissue datasets evaluated with GTEx, CRE–gene pairs from all cell types within each dataset were first combined, and a single 2 *×* 2 contingency table was then constructed using the corresponding tissue-specific eQTL reference. A one-sided Fisher exact test was used to test whether the fraction of eQTL-positive pairs was higher among significant than nonsignificant CRE–gene pairs. The resulting Fisher exact *p*-value was used to quantify enrichment significance.

### 4.6 GWAS variant enrichment analysis

We evaluated whether CREs identified by each method were enriched for putative causal GWAS variants using publicly available FinnGen [35] and UK Biobank [36] fine-mapping results from FINEMAP [105] and SuSiE [103], with PIP *≥* 0.2. For the brain dataset, we additionally evaluated enrichment using Alzheimer’s disease (AD) GWAS variants reported by Bellenguez et al. [37] and Schwartzentruber et al. [38], retaining genome-wide significant variants with *p <* 5 *×* 10^*−*8^. Common background variants were obtained from the European population of the 1000 Genomes Project and restricted to variants with minor allele frequency (MAF) *>* 1% [106]. For each scMultiome dataset, a set of biologically relevant GWAS traits was predefined based on the corresponding tissue or biological context (Supplementary Table S4).

Method-specific CRE annotations were constructed separately for each dataset by combining CREs involved in significant CRE–gene links at an FDR cutoff of 0.1 across all cell types and merging overlapping intervals. The resulting set of CRE intervals was denoted by *A*. GWAS enrichment was evaluated at the variant level, based on whether a variant fell within *A*.

For each biology-matched GWAS trait *t*, let *L*_*t*_ denote the set of GWAS loci for that trait. The trait-level causal variant enrichment for annotation *A* was defined as

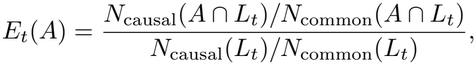

where *N*_causal_ and *N*_common_ denote the numbers of putative causal variants and common background variants, respectively. Thus, *E*_*t*_(*A*) compares the causal-to-common variant ratio within the CRE annotation with the corresponding causal-to-common variant ratio across all GWAS loci for trait *t*. Finally, the overall enrichment score for CRE annotation *A* was defined as

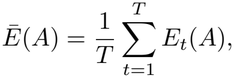

where *T* is the number of biology-matched GWAS traits for the dataset. The 95% confidence interval for the overall enrichment score was obtained by bootstrap resampling the *T* matched traits with replacement and recomputing *Ē*(*A*) for each bootstrap sample.

### 4.7 ClinVar variant density analysis

We evaluated whether CREs identified by each method were enriched for clinically reported ClinVar variants [39]. In addition to method-specific CRE annotations, three broader reference annotations were considered: all ATAC peaks in each scMultiome dataset, ENCODE candidate cis-regulatory elements (cCREs) [40], and all noncoding regions of the genome.

Method-specific CRE annotations were constructed separately for each dataset by combining CREs involved in significant CRE–gene links at an FDR cutoff of 0.1 across all cell types and merging overlapping intervals. For each annotation *A*, ClinVar variant density was defined as

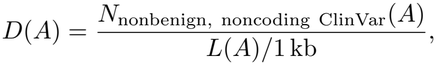

where *N*_nonbenign, noncoding ClinVar_(*A*) denotes the number of noncoding nonbenign ClinVar variants within annotation *A*, and *L*(*A*) denotes the total genomic length of the annotation. Thus, *D*(*A*) represents the density of noncoding nonbenign ClinVar variants per kb.

ClinVar variant densities were calculated for the CRE annotations identified by Calibre, scMultiMap, and Signac in each dataset and compared with the three reference annotations (all ATAC peaks, ENCODE cCREs, and all noncoding regions).

### 4.8 GO enrichment analysis

GO biological process (BP) enrichment analysis was performed using the `enrichGO` function from the R package `clusterProfiler` (v4.6.2), with human gene annotations from the R annotation package `org.Hs.eg.db` (v3.16.0). Gene symbols were converted to Entrez IDs using the R package `AnnotationDbi` (v1.60.2). For each gene set, enrichment was assessed using a one-sided hypergeometric over-representation test, with multiple-testing correction by the Benjamini–Hochberg procedure. GO terms with adjusted *p <* 0.05 were considered significant, and the ten most significant terms for each gene set were retained for visualization. Gene ratios were calculated as the number of input genes annotated to each GO term divided by the total number of input genes successfully mapped to Entrez IDs.

### 4.9 TF motif enrichment analysis

TF motif enrichment was assessed for each peak set using position frequency matrices from the JASPAR2018 CORE vertebrate database, accessed through the R packages `TFBSTools` (v1.36.0) and `JASPAR2018` (v1.1.1). Peak sequences were obtained from the GRCh38 reference genome using the R package `BSgenome.Hsapiens.UCSC.hg38` (v1.4.5), and motif occurrences within peaks were identified using the R package `motifmatchr` (v1.20.0; default motif-matching *p*-value cutoff 5 *×* 10^*−*5^). For each motif, enrichment was evaluated by comparing the fraction of motif-containing peaks in the target set with that in the tested-peak background using a one-sided Fisher exact test. Odds ratios quantified the magnitude of enrichment relative to the background, and *p*-values were adjusted using the BH procedure. Motifs with adjusted *p <* 0.05 were considered significantly enriched.

### 4.10 Evaluation of dynamic CRE–gene links with experimental evidence

We evaluated CRE–gene links identified by the dynamic and non-dynamic Calibre models in the HSPC dataset along the HSC–EryP and HSC–MkP trajectories, using external experimental evidence of dynamic regulatory changes during erythroid and megakaryocytic differentiation. We used three experimental references for the HSC–EryP trajectory and one for the HSC–MkP trajectory, as described below.

#### Chromatin-state map for HSC–EryP trajectory

Romano et al. [65] provided chromatin-state annotations for regulatory elements (including promoters, enhancers, and super-enhancers) across three stages of human erythroid differentiation: hematopoietic stem and progenitor cells (HSPCs), early erythroid progenitors (EProg), and late erythroid precursors (EPrec). Regulatory elements were annotated as active, weak, or bivalent and assigned to putative target genes. A candidate CRE–gene pair tested by Calibre was classified as positive if (i) the CRE overlapped a Romano regulatory element assigned to the same gene and (ii) the chromatin-state annotation of that element differed across at least two of the three developmental stages.

#### GATA-switch ChIP–seq for HSC–EryP trajectory

Romano et al. [65] also profiled stage-specific GATA-factor occupancy using ChIP–seq in HSPCs, EProg, EPrec, and identified genomic sites showing GATA-factor switching during erythroid differentiation. These sites capture stage-dependent changes in TF occupancy, particularly the replacement of GATA2 by GATA1, providing experimental evidence of dynamic regulatory activity. A candidate CRE–gene pair tested by Calibre was classified as positive if (i) the CRE overlapped a Romano regulatory element assigned to the same gene and (ii) that element contained at least one reported GATA-switch site.

#### Dynamic GATA1 HiChIP for HSC–EryP trajectory

Li et al. [66] profiled GATA1-associated chromatin interactions during human erythroid differentiation using HiChIP and identified differential chromatin interactions between early (Ery-Pro, Day 5) and late (Ery-Pre, Day 12) erythroid stages. These differential interactions provide experimental evidence of dynamic changes in chromatin contacts during erythroid differentiation. We retained differential interactions with FDR *<* 0.01 and | log_2_ FC| *>* 1, following the criteria used in the original study [66]. A candidate CRE–gene pair tested by Calibre was classified as positive if (i) the CRE overlapped one anchor of a retained differential interaction and (ii) the transcription start site (TSS) of the corresponding gene overlapped the opposite anchor.

#### Dynamic Hi-C for HSC–MkP trajectory

Bond et al. [67] profiled chromatin interactions using Hi-C during PMA-induced megakaryocyte-like differentiation of human K562 cells at 0, 6, and 72 hours after treatment. We retained differential chromatin loops with | log_2_ FC| *>* 1.5 and adjusted *p <* 0.05, following the criteria used in the original study [67]. Loops with increased or decreased contact frequencies during differentiation were classified as gained or lost, respectively. Both gained and lost loops were used as experimental evidence of dynamic changes in chromatin contacts during megakaryocytic differentiation. A candidate CRE–gene pair tested by Calibre was classified as positive if (i) the CRE overlapped one anchor of a retained differential loop and (ii) the TSS of the corresponding gene overlapped the opposite anchor.

#### Enrichment analysis

For each trajectory, a common analysis universe was defined using CRE–gene pairs tested by both the dynamic and non-dynamic Calibre models, ensuring that both models were evaluated on the same set of pairs. Significant CRE–gene pairs identified by each model were defined at an FDR cutoff of 0.1. For each experimental reference, CRE–gene pairs were classified by model significance status (significant or nonsignificant) and experimental support (positive or negative), yielding a 2 *×* 2 contingency table. A one-sided Fisher exact test was performed separately for each model and experimental reference to assess enrichment of experimentally supported pairs among significant CRE–gene links. The resulting odds ratios and their exact 95% confidence intervals were used to quantify the strength of enrichment.

### 4.11 Clustering of dynamic CRE–gene association patterns

To characterize diverse patterns of regulatory changes along cellular trajectories, we separately clustered significant dynamic CRE–gene links identified by Calibre along the HSC–EryP and HSC–MkP trajectories in the HSPC dataset. For each significant dynamic link, we evaluated the estimated pseudotime-dependent component of the CRE–gene association, 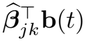, at 101 equally spaced pseudotime points between 0 and 1 to obtain a dynamic association curve. Each curve was standardized to have mean zero and unit standard deviation across the 101 pseudotime points, allowing clustering to capture the shape of the association curve rather than its overall magnitude. We performed principal component analysis (PCA) on the standardized curves and applied *k*-means clustering to the scores of the first 15 principal components (PCs). The optimal number of clusters was determined separately for each trajectory by maximizing the average silhouette score over *k* = 2, … , 10.

## Data availability

All scMultiome datasets analyzed in this study are publicly available. Gene Expression Omnibus (GEO) datasets include arthritis (GSE243917), BMMC (GSE194122), Dogma-seq (GSE156478), SHARE-seq (GSE140203), pituitary (GSE178453), brain (GSE214979), kidney (GSE254185) and HSPC (GSE305370). The PBMC dataset was obtained from the 10x Genomics website [24]. The heart dataset was obtained from ArrayExpress/BioStudies under E-MTAB-12916 and E-MTAB-12919. The skin dataset is available from Zenodo (10.5281/zenodo.15022507); the raw sequencing data are available in SRA under BioProject PRJNA1402391.

## Code availability

The R package Calibre is publicly available at https://github.com/chexjiang/Calibre.

## Acknowledgements

The authors appreciate the comments and feedback from the Junction of Statistics and Biology members (https://jsb-lab.org).

## Author contributions

### Contributions

C.F.J. and J.J.L. conceptualized the study. C.F.J. developed the methodology and software, performed the analyses, interpreted the results, and wrote the manuscript. C.W. contributed to methodology development. S.S. advised on real-data analyses and biological interpretation. J.J.L. supervised the study and revised the manuscript.

### Corresponding author

Correspondence to Jingyi Jessica Li.

