## Supplementary for "Calibre: calibrated inference of context-dependent *cis*-regulatory element–gene links from single-cell multiome data"

[*]Correspondence: lijy03@fredhutch.org

### S1 Supplementary Methods

#### S1.1 Calibre-NB for context-dependent CRE–gene link inference

Calibre supports either a Poisson GLM (default) or an NB GLM as the base model (the latter denoted by Calibre-NB). Calibre-NB follows the same modeling and FDR calibration frameworks described in Methods, but uses an NB GLM instead of a Poisson GLM. Below, we describe the Calibre-NB formulation for all three inference tasks using the same notation.

**General model formulation.** For each candidate CRE–gene pair $(j, k)$, Calibre-NB models gene expression conditional on CRE accessibility, biological context, and covariates using an NB GLM:

$$
\begin{gathered}
Y_{ik} \mid X_{ij}, c_i, \mathbf{z}_i \sim \mathrm{NB}(\mu_{ijk}, \phi_{jk}), \\
\log(\mu_{ijk}) = \alpha_{jk} + g_{jk}(c_i) + \left\{ \rho_{jk} + \boldsymbol{\beta}_{jk}^{\top} \mathbf{b}(c_i) \right\} X_{ij} + \boldsymbol{\gamma}_{jk}^{\top} \mathbf{z}_i,
\end{gathered}
\tag{S1}
$$

where $\mu_{ijk}$ is the conditional mean expression of gene $k$ in cell $i$, and $\phi_{jk}$ is the NB dispersion parameter such that $\mathrm{Var}(Y_{ik} \mid X_{ij}, c_i, \mathbf{z}_i) = \mu_{ijk} + \phi_{jk}\mu_{ijk}^2$. The mean structure and its specifications for cell-type-specific, differential, and dynamic link inference are identical to those of the Poisson formulation (Methods; Supplementary Table S1). Accordingly, Calibre-NB formulates all three inference tasks through the same hypothesis test:

$$
H_{0,jk} : \boldsymbol{\beta}_{jk} = \mathbf{0} \qquad \text{versus} \qquad H_{1,jk} : \boldsymbol{\beta}_{jk} \neq \mathbf{0}.
$$

Calibre-NB applies the same three-step FDR calibration framework as the Poisson formulation, with synthetic null data generation adapted to the NB mean–variance relationship, as follows.

**(1) Synthetic null data generation.** For each candidate CRE–gene pair $(j, k)$, Calibre-NB first fits the NB GLM in Eq. (S1), specified for the corresponding inference task, to the original data $(Y_{ik}, X_{ij}, c_i, \mathbf{z}_i)$ and obtains the fitted mean $\widehat{\mu}_{ijk}$, the estimated dispersion $\widehat{\phi}_{jk}$, and other regression parameter estimates. Calibre-NB then computes standardized Pearson residuals from the fitted NB GLM as follows. Let

$$
r_{ijk} = \frac{Y_{ik} - \widehat{\mu}_{ijk}}{\sqrt{\widehat{\mu}_{ijk} + \widehat{\phi}_{jk}\widehat{\mu}_{ijk}^2}}
$$

denote the Pearson residual, and let

$$
\widehat{w}_{ijk} = \frac{\widehat{\mu}_{ijk}}{1 + \widehat{\phi}_{jk}\widehat{\mu}_{ijk}}
$$

denote the iteratively reweighted least-squares (IRLS) weight from the fitted NB GLM. Then the corresponding leverage $h_{ijk} = [\mathbf{H}_{jk}]_{ii}$ is obtained from the hat matrix

$$
\mathbf{H}_{jk} = \mathbf{W}_{jk}^{1/2} \mathbf{D}_{jk} (\mathbf{D}_{jk}^{\top} \mathbf{W}_{jk} \mathbf{D}_{jk})^{-1} \mathbf{D}_{jk}^{\top} \mathbf{W}_{jk}^{1/2},
$$

where $\mathbf{D}_{jk}$ is the design matrix of the NB GLM specified for the corresponding inference task, and $\mathbf{W}_{jk} = \mathrm{diag}(\widehat{w}_{1jk}, \ldots, \widehat{w}_{njk})$. The standardized Pearson residual is then defined by adjusting for leverage:

$$
e_{ijk} = \frac{r_{ijk}}{\sqrt{1 - h_{ijk}}}.
$$

To generate synthetic null data under the null hypothesis $H_{0,jk} : \boldsymbol{\beta}_{jk} = \mathbf{0}$, Calibre-NB removes the fitted effect of interest by setting $\boldsymbol{\beta}_{jk}^{0} = \mathbf{0}$ while retaining all other fitted effects and the estimated dispersion. This yields the null mean

$$
\begin{aligned}
\widetilde{\mu}_{ijk} &= \exp\left\{ \widehat{\alpha}_{jk} + \widehat{g}_{jk}(c_i) + \left[ \widehat{\rho}_{jk} + (\boldsymbol{\beta}_{jk}^{0})^{\top} \mathbf{b}(c_i) \right] X_{ij} + \widehat{\boldsymbol{\gamma}}_{jk}^{\top} \mathbf{z}_i \right\} \\
&= \exp\left\{ \widehat{\alpha}_{jk} + \widehat{g}_{jk}(c_i) + \widehat{\rho}_{jk} X_{ij} + \widehat{\boldsymbol{\gamma}}_{jk}^{\top} \mathbf{z}_i \right\},
\end{aligned}
$$

and the corresponding model-based null variance

$$
\widetilde{V}_{ijk} = \widetilde{\mu}_{ijk} + \widehat{\phi}_{jk}\widetilde{\mu}_{ijk}^2.
$$

As in the Poisson formulation, this construction removes the fitted CRE–gene association for cell-type-specific link inference, the fitted difference in CRE–gene association between the two groups for differential link inference, and the fitted pseudotime-dependent component of the CRE–gene association for dynamic link inference. In all three cases, the remaining fitted effects and the estimated dispersion are retained.

The standardized Pearson residuals $e_{ijk}$ are then resampled with replacement across cells to obtain $\widetilde{e}_{ijk}$. For each candidate CRE–gene pair $(j, k)$, the synthetic null response for cell $i$ is constructed as

$$\widetilde{Y}_{ik}^{(j)} = \widetilde{\mu}_{ijk} + \widetilde{e}_{ijk}\sqrt{\widetilde{V}_{ijk}(1 - h_{ijk})},$$

rounded to the nearest non-negative integer.

This semi-parametric construction combines the parametric mean–variance structure of the NB GLM with nonparametric resampling of empirical residual variation. By removing the fitted effect of interest from the mean structure while retaining other fitted effects, estimated dispersion, and resampled residual variation, Calibre-NB constructs a synthetic null reference for calibrating CRE–gene link test statistics across all three inference tasks.

**(2) Computation of test statistics.** For each CRE–gene pair $(j, k)$, Calibre-NB applies the same testing procedure to the original data $(Y_{ik}, X_{ij}, c_i, \mathbf{z}_i)$ and synthetic null data $(\widetilde{Y}_{ik}^{(j)}, X_{ij}, c_i, \mathbf{z}_i)$ in parallel, yielding the original test statistic $\widehat{T}_{jk}$ and synthetic null test statistic $\widetilde{T}_{jk}$. The choice of test statistic is identical to that of the Poisson formulation (Supplementary Table S1).

For cell-type-specific and differential link inference, where $\boldsymbol{\beta}_{jk} = (\beta_{jk})$ is one-dimensional $(L = 1)$, Calibre-NB uses the Wald $z$-statistics:

$$\widehat{T}_{jk} = \frac{\widehat{\beta}_{jk}}{\mathrm{SE}(\widehat{\beta}_{jk})}, \qquad \widetilde{T}_{jk} = \frac{\widetilde{\beta}_{jk}}{\mathrm{SE}(\widetilde{\beta}_{jk})},$$

where $\widehat{\beta}_{jk}$ and $\widetilde{\beta}_{jk}$ are the estimates of the coefficient of interest from the original and synthetic null data, respectively.

For dynamic link inference under the default quadratic model $(L = 2)$, Calibre-NB uses the joint Wald $\chi^2$ statistics to test the two interaction coefficients simultaneously:

$$\widehat{T}_{jk} = \widehat{\boldsymbol{\beta}}_{jk}^{\top} \widehat{\mathbf{V}}_{jk}^{-1} \widehat{\boldsymbol{\beta}}_{jk}, \qquad \widetilde{T}_{jk} = \widetilde{\boldsymbol{\beta}}_{jk}^{\top} \widetilde{\mathbf{V}}_{jk}^{-1} \widetilde{\boldsymbol{\beta}}_{jk},$$

where $\widehat{\boldsymbol{\beta}}_{jk}$ and $\widetilde{\boldsymbol{\beta}}_{jk}$ are the estimated vectors of interaction coefficients from the original and synthetic null data, respectively, and $\widehat{\mathbf{V}}_{jk}$ and $\widetilde{\mathbf{V}}_{jk}$ are their corresponding estimated covariance matrices. For the alternative spline model, Calibre-NB uses the approximate $\chi^2$ statistic for the smooth interaction term, as reported by `mgcv::summary.gam` in R.

**(3) FDR calibration.** Calibre-NB applies the same FDR calibration procedure as the Poisson formulation, using the original and synthetic null test statistics across candidate CRE–gene pairs to estimate the FDP, select the discovery threshold for a target FDR level, and compute Calibre $q$-values. For a user-specified FDR level $q \in (0, 1)$, CRE–gene pairs with $\widehat{q}_{jk} \leq q$ are selected as significant links.

The complete Calibre-NB algorithm is summarized in Supplementary Algorithm S1.

#### S1.2 Spline refitting for dynamic CRE–gene link inference

For dynamic link inference, Calibre uses quadratic basis functions by default and employs Pearson dispersion of the fitted GLM as a diagnostic measure of model fit. Extremely large Pearson dispersion indicates poor quadratic model fit, although such cases are rare in practice. As a practical safeguard, Calibre refits the corresponding CRE–gene pairs using the more flexible spline model.

For each candidate CRE–gene pair $(j, k)$ with a fitted quadratic model, Calibre computes the Pearson dispersion statistic:

$$\widehat{\psi}_{jk} = \frac{1}{\mathrm{df}_{jk}} \sum_{i=1}^{n} \frac{(Y_{ik} - \widehat{\mu}_{ijk})^2}{V(\widehat{\mu}_{ijk})}, \tag{S2}$$

where $\mathrm{df}_{jk}$ denotes the residual degrees of freedom and $V(\widehat{\mu}_{ijk})$ denotes the fitted conditional variance under the model.

If $\widehat{\psi}_{jk}$ exceeds a user-specified threshold (1,000 by default), Calibre refits the corresponding CRE–gene pair using thin-plate regression splines implemented in the R package `mgcv`, with the basis dimension parameter set to 5 by default. If successful, the spline fit replaces the quadratic fit for subsequent synthetic null data generation and computation of test statistics; otherwise, the original quadratic fit is retained. Spline refitting is performed independently for individual CRE–gene pairs.

Across all our real-data dynamic link analyses, spline refitting was triggered only for the HSC–MkP trajectory in the HSPC dataset, involving approximately 0.27% (640 out of 233,322) of the candidate CRE–gene pairs. Spline refitting reduced Pearson dispersion for all 640 pairs, with a median fold reduction of approximately $8.0 \times 10^4$ (Supplementary Fig. S14). These results demonstrate that spline refitting can substantially reduce excessive Pearson dispersion in the rare cases where it is needed.

##### S1.3 Model-based simulation

**Model-based simulation for cell-type-specific CRE–gene link inference.** We conducted model-based simulations to assess FDR control and statistical power for cell-type-specific CRE–gene link inference. The simulations were designed to mimic inference within a single predefined cell type, with all simulated cells belonging to the same cell population. Each simulated dataset contained $n$ cells and 500 CRE–gene pairs. Following the notation in Methods, for candidate pair $(j, k)$ and cell $i$, binary chromatin accessibility was generated as $X_{ij} \sim \text{Bernoulli}(0.2)$. The mean of the count component was defined as

$$\mu_{ijk} = \exp\left(\alpha + \beta_{jk} X_{ij}\right),$$

with $\alpha = 1$. For simplicity, no additional covariates were included in the simulation. Here, $\beta_{jk}$ is the CRE–gene link effect, and thus $\exp(\beta_{jk})$ represents the ratio of expected RNA counts between cells with accessible and inaccessible peaks.

Conditional on peak accessibility $X_{ij}$, the paired gene expression $Y_{ik}$ was generated under three data-generating processes, representing both correctly specified and misspecified settings for the fitted Poisson model. Under the Poisson model, $Y_{ik} \mid X_{ij} \sim \text{Poisson}(\mu_{ijk})$; under the NB model, $Y_{ik} \mid X_{ij} \sim \text{NB}(\mu_{ijk}, \phi = 2)$; under the zero-inflated NB model, an NB count was generated using the same parameters as in the NB model and was independently replaced by a structural zero with probability 0.3.

For settings with non-null CRE–gene links, 20% of the 500 pairs were designated as non-null with link effect $\beta_{jk} = \beta$, while the remaining 80% were null with $\beta_{jk} = 0$. We varied the non-null CRE–gene link effect over $\beta \in \{0.1, 0.2, 0.3, 0.4, 0.5, 0.6, 0.8, 1.0, 1.2\}$. For settings with only null CRE–gene links, all 500 pairs had $\beta_{jk} = 0$.

Simulations were performed with $n \in \{100, 200, 300, 400\}$ cells under each of the three data-generating processes and ten effect-size settings, with 30 independent replicates per setting. All methods were evaluated at a target FDR level of 0.1. Empirical FDR and power were summarized by their means and standard errors across replicates.

**Model-based simulation for differential CRE–gene link inference.** We conducted model-based simulations to assess FDR control and statistical power for differential CRE–gene link inference. The simulations were designed to mimic inference between two biological groups, with cells equally divided between Control and Case groups. Each simulated dataset contained $n$ cells and 400 CRE–gene pairs. For candidate pair $(j, k)$ and cell $i$, binary chromatin accessibility was generated as $X_{ij} \sim \text{Bernoulli}(0.4)$. Let $C_i = 0$ for Control cells and $C_i = 1$ for Case cells. Following the notation in Methods, the mean of the count component was defined as

$$\mu_{ijk} = \exp\left(\alpha + \delta C_i + (\rho + \beta_{jk} C_i) X_{ij}\right),$$

with $\alpha = 1$, $\delta = 0.2$, and $\rho = 0.5$. The interaction coefficient $\beta_{jk}$ represents the differential CRE–gene link effect, such that the CRE–gene link effect is $\rho$ in the Control group and $\rho + \beta_{jk}$ in the Case group. Thus, $\exp(\beta_{jk})$ represents the ratio of CRE-associated expression fold changes between the Case and Control groups.

Conditional on peak accessibility $X_{ij}$ and group $C_i$, gene expression $Y_{ik}$ was generated under three data-generating processes, representing both correctly specified and misspecified settings for the fitted Poisson model. Under the Poisson model, $Y_{ik} \mid X_{ij}, C_i \sim \text{Poisson}(\mu_{ijk})$; under the NB model, $Y_{ik} \mid X_{ij}, C_i \sim$

$\mathrm{NB}(\mu_{ijk}, \phi = 10)$; under the zero-inflated NB model, an NB count was generated using the same parameters as in the NB model and was independently replaced by a structural zero with probability 0.3.

For settings with non-null differential CRE–gene links, 20% of the 400 pairs were designated as non-null with differential link effect $\beta_{jk} = \beta$, while the remaining 80% were null with $\beta_{jk} = 0$. We varied the non-null differential CRE–gene link effect over $\beta \in \{0.2, 0.4, 0.6, 0.8, 1.0, 1.2, 1.4\}$. For settings with only null differential CRE–gene links, all 400 pairs had $\beta_{jk} = 0$.

Simulations were performed with $n \in \{100, 200, 300, 400\}$ cells under each of the three data-generating processes and eight differential-effect settings, with 30 independent replicates per setting. All methods were evaluated at a target FDR level of 0.1. Empirical FDR and power were summarized by their means and standard errors across replicates.

**Model-based simulation for dynamic CRE–gene link inference.** We conducted model-based simulations to assess FDR control and statistical power for dynamic CRE–gene link inference. The simulations were designed to mimic inference along a prespecified cellular trajectory with known pseudotime. Each simulated dataset contained $n$ cells and 500 candidate CRE–gene pairs. For cell $i$, pseudotime was generated as $T_i \sim \mathrm{Uniform}(0, 1)$. For candidate pair $(j, k)$, binary chromatin accessibility was generated as $X_{ij} \sim \mathrm{Bernoulli}(0.2)$. For simplicity, baseline gene expression was assumed to be constant along pseudotime, and no additional covariates were included. Following the general model formulation in Methods, the mean of the count component was defined as

$$\mu_{ijk} = \exp\left\{\alpha + \{\rho_{jk} + D_{jk}(T_i)\}X_{ij}\right\},$$

with $\alpha = 1$, where $\rho_{jk}$ is the constant CRE–gene association component and $D_{jk}(t)$ is the pseudotime-dependent dynamic component. Thus, the CRE–gene link strength at pseudotime $t$ is $\rho_{jk} + D_{jk}(t)$.

For non-null dynamic CRE–gene links, we set

$$D_{jk}(T_i) = \delta q_r(T_i),$$

where $\delta$ is the dynamic effect size and $q_r(t)$ is a normalized function representing one of three dynamic patterns: linear, quadratic, or spline (Supplementary Fig. S9). The corresponding raw functions were defined as

$$\left\{\begin{aligned} f_{\text{linear}}(t) &= 2t - 1, \\ f_{\text{quadratic}}(t) &= 6\left(t - \frac{1}{2}\right)^2 - \frac{1}{2}, \\ f_{\text{spline}}(t) &= 0.70\sin(2\pi t) + 0.30\sin(4\pi t). \end{aligned}\right.$$

For each simulated dataset, each raw function was centered over the simulated pseudotimes and scaled to have a maximum absolute value of one:

$$q_r(T_i) = \frac{f_r(T_i) - \overline{f}_r}{\max_{1 \le \ell \le n}\left|f_r(T_\ell) - \overline{f}_r\right|}, \qquad \overline{f}_r = \frac{1}{n}\sum_{i=1}^{n} f_r(T_i).$$

Consequently, the normalized dynamic component has zero average across the simulated pseudotimes, and $\delta$ represents its maximum absolute amplitude on the log-association scale.

To ensure zero marginal CRE–gene association when pseudotime was ignored, the constant association component $\rho_{jk}$ was adjusted according to the dynamic effect:

$$\rho_{jk} = -\log\left\{\frac{1}{n}\sum_{i=1}^{n}\exp\left[\delta q_r(T_i)\right]\right\}.$$

This construction ensures that the marginal CRE–gene association is zero when averaging over the simulated pseudotimes, despite pseudotime-varying association. Consequently, conventional non-dynamic inference is not expected to detect these links, whereas dynamic inference can identify their pseudotime-dependent variation. These simulations therefore evaluate whether Calibre (dynamic version) can detect dynamic CRE–gene links that would be missed by conventional non-dynamic inference.

Conditional on chromatin accessibility $X_{ij}$ and pseudotime $T_i$, gene expression $Y_{ik}$ was generated under three data-generating processes, representing both correctly specified and misspecified settings for the fitted Poisson model. Under the Poisson model, $Y_{ik} \mid X_{ij}, T_i \sim \mathrm{Poisson}(\mu_{ijk})$; under the NB model, $Y_{ik} \mid X_{ij}, T_i \sim$

$\mathrm{NB}(\mu_{ijk}, \phi = 0.1)$, with variance $\mu_{ijk} + 0.1\mu_{ijk}^2$; under the zero-inflated NB model, an NB count was generated using the same parameters as in the NB model and was independently replaced by a structural zero with probability 0.2.

For settings with non-null dynamic CRE–gene links, 20% of the 500 pairs were designated as non-null with dynamic effect $D_{jk}(t) = \delta q_r(t)$, while the remaining 80% were null with $\rho_{jk} = 0$ and $D_{jk}(t) = 0$. We varied the non-null dynamic effect size over $\delta \in \{0.2, 0.4, 0.6, 0.8, 1.0, 1.2, 1.4, 1.6\}$. For settings with only null dynamic links, all 500 pairs had $\rho_{jk} = 0$ and $D_{jk}(t) = 0$.

Simulations were performed with $n \in \{200, 400, 600, 800\}$ cells under each of the three data-generating processes and three dynamic patterns, with 30 independent replicates per setting. All methods were evaluated at a target FDR level of 0.1. Empirical FDR and power were summarized by their means and standard errors across replicates.

#### S1.4 Permutation-based null simulation

**Permutation-based null simulation for cell-type-specific CRE–gene link inference.** We conducted a permutation-based null simulation for cell-type-specific CRE–gene link inference using a real PBMC scMultiome dataset [1]. The analysis was restricted to T cells (6,176 cells) and 1,000 randomly selected CRE–gene pairs. For the permutation-based null benchmark, we generated 1,000 independent null replicates by permuting the ATAC matrix across cells while keeping the RNA count matrix unchanged. Because the permutation removes CRE–gene links by construction, any significant CRE–gene link identified in these null datasets was considered a false discovery. At an FDR threshold of 0.05, false-discovery control was summarized by the number of replicates with at least one false discovery, for which the ideal value is zero.

**Permutation-based null simulation for differential CRE–gene link inference.** We conducted a permutation-based null simulation for differential CRE–gene link inference using a real brain scMultiome dataset from two groups (AD patients and healthy controls) [2]. From this dataset, we randomly subsampled 400 microglia cells, including 200 AD cells and 200 control cells, and retained 1,000 candidate CRE–gene pairs. For the permutation-based null benchmark, we generated 1,000 independent null replicates by randomly permuting group labels across cells while keeping the RNA and ATAC matrices unchanged. Because this permutation removes differences in CRE–gene links between the two groups by construction, any significant differential CRE–gene link identified in the null replicates was considered a false discovery. At an FDR threshold of 0.05, we summarized false-discovery control by the number of replicates with at least one false discovery, for which the ideal value is zero.

### S2 Supplementary Algorithms

**Algorithm S1:** Calibre for context-dependent CRE–gene link inference

**Input :** RNA count matrix $\mathbf{Y} \in \mathbb{N}_0^{n \times m}$; binarized chromatin accessibility matrix $\mathbf{X} \in \{0,1\}^{n \times p}$; covariate matrix $\mathbf{Z} \in \mathbb{R}^{n \times d}$; candidate CRE–gene pairs $\mathcal{P}$; distribution `Poisson` (default) or `NB`; analysis mode `link`, `diff`, or `dynamic`; group indicator $\mathbf{C} \in \{0,1\}^n$ if mode is `diff`; pseudotime $\mathbf{t} \in \mathbb{R}^n$, basis type `quadratic` (default) or `spline` if mode is `dynamic`; target FDR level $q \in (0,1)$.

**Output:** Calibre $q$-values $\{\widehat{q}_{jk} : (j,k) \in \mathcal{P}\}$ and significant CRE–gene link set $\widehat{\mathcal{S}}(\tau_q) \subseteq \mathcal{P}$.

**Model specification:** Specify the biological context $c_i$ and model components $g_{jk}(c_i)$, $\rho_{jk}$, and $\mathbf{b}(c_i)$ according to the analysis mode and basis type (Supplementary Table S1). For each candidate pair $(j,k) \in \mathcal{P}$, test $H_{0,jk} : \boldsymbol{\beta}_{jk} = \mathbf{0}$ versus $H_{1,jk} : \boldsymbol{\beta}_{jk} \neq \mathbf{0}$;

**Step 1: Synthetic null data generation**;

**foreach** $(j,k) \in \mathcal{P}$ **do**

- Fit the specified model to the original data $Y_{ik} \mid X_{ij}, c_i, \mathbf{z}_i \sim \mathrm{Pois}(\mu_{ijk})$ or $\mathrm{NB}(\mu_{ijk}, \phi_{jk})$, $i = 1, \ldots, n$:

  $$\log(\mu_{ijk}) = \alpha_{jk} + g_{jk}(c_i) + \{\rho_{jk} + \boldsymbol{\beta}_{jk}^{\top} \mathbf{b}(c_i)\} X_{ij} + \boldsymbol{\gamma}_{jk}^{\top} \mathbf{z}_i.$$

  Define the fitted variance function $\widehat{V}_{jk}(\mu) = \mu$ for Poisson or $\widehat{V}_{jk}(\mu) = \mu + \widehat{\phi}_{jk} \mu^2$ for NB, where $\widehat{\phi}_{jk}$ is the estimated NB dispersion parameter;
- **if** mode is `dynamic` and the quadratic model is successfully fitted **then**
  - Compute Pearson dispersion $\widehat{\psi}_{jk} \leftarrow \frac{1}{\mathrm{df}_{jk}} \sum_{i=1}^{n} (Y_{ik} - \widehat{\mu}_{ijk})^2 / \widehat{V}_{jk}(\widehat{\mu}_{ijk})$;
  - **if** $\widehat{\psi}_{jk} > 1{,}000$ (default threshold) **then** refit using thin-plate splines and replace the quadratic fit;
- **end**
- Obtain the fitted mean $\widehat{\mu}_{ijk}$, corresponding parameter estimates, and leverage $h_{ijk}$;
- Compute standardized Pearson residuals $e_{ijk} \leftarrow (Y_{ik} - \widehat{\mu}_{ijk}) / \sqrt{\widehat{V}_{jk}(\widehat{\mu}_{ijk})(1 - h_{ijk})}$;
- Remove the fitted effect of interest by setting $\boldsymbol{\beta}_{jk}^{0} = \mathbf{0}$ while retaining all other fitted effects, yielding the null mean $\widetilde{\mu}_{ijk} \leftarrow \exp\{\widehat{\alpha}_{jk} + \widehat{g}_{jk}(c_i) + \widehat{\rho}_{jk} X_{ij} + \widehat{\boldsymbol{\gamma}}_{jk}^{\top} \mathbf{z}_i\}$;
- Sample $\widetilde{e}_{1jk}, \ldots, \widetilde{e}_{njk}$ with replacement from $\{e_{1jk}, \ldots, e_{njk}\}$;
- Set $\widetilde{Y}_{ik}^{(j)} \leftarrow \widetilde{\mu}_{ijk} + \widetilde{e}_{ijk} \sqrt{\widehat{V}_{jk}(\widetilde{\mu}_{ijk})(1 - h_{ijk})}$, $i = 1, \ldots, n$, rounded to the nearest non-negative integer;

**end**

**Step 2: Computation of test statistics**;

**foreach** $(j,k) \in \mathcal{P}$ **do**

- Use the model fitted to the original data in Step 1 and fit the same model to the synthetic null data using $\widetilde{Y}_{ik}^{(j)}$ as the response;
- **if** mode is `link` or `diff`, **then** $\widehat{T}_{jk} \leftarrow \widehat{\beta}_{jk} / \mathrm{SE}(\widehat{\beta}_{jk})$ and $\widetilde{T}_{jk} \leftarrow \widetilde{\beta}_{jk} / \mathrm{SE}(\widetilde{\beta}_{jk})$;
- **else if** mode is `dynamic` and the fitted model uses quadratic basis functions, **then** $\widehat{T}_{jk} \leftarrow \widehat{\boldsymbol{\beta}}_{jk}^{\top} \widehat{\mathbf{V}}_{jk}^{-1} \widehat{\boldsymbol{\beta}}_{jk}$ and $\widetilde{T}_{jk} \leftarrow \widetilde{\boldsymbol{\beta}}_{jk}^{\top} \widetilde{\mathbf{V}}_{jk}^{-1} \widetilde{\boldsymbol{\beta}}_{jk}$;
- **else if** mode is `dynamic` and the fitted model uses spline basis functions, **then** obtain $\widehat{T}_{jk}$ and $\widetilde{T}_{jk}$ as the approximate $\chi^2$ statistics for the smooth interaction term from the original and synthetic null data, respectively;

**end**

**Step 3: FDR calibration**;

Define the set of candidate thresholds $\mathcal{T} \leftarrow \{|\widehat{T}_{jk}| : (j,k) \in \mathcal{P}\}$;

For each $t \in \mathcal{T}$, compute

$$\widehat{\mathrm{FDP}}(t) = \frac{\#\{(j,k) \in \mathcal{P} : |\widetilde{T}_{jk}| \geq t\}}{\max\{\#\{(j,k) \in \mathcal{P} : |\widehat{T}_{jk}| \geq t\}, 1\}}.$$

Set $\tau_q \leftarrow \min\{t \in \mathcal{T} : \widehat{\mathrm{FDP}}(t) \leq q\}$, or $\tau_q \leftarrow +\infty$ if no such threshold exists;

Select significant CRE–gene links $\widehat{\mathcal{S}}(\tau_q) \leftarrow \{(j,k) \in \mathcal{P} : |\widehat{T}_{jk}| \geq \tau_q\}$;

For each $(j,k) \in \mathcal{P}$, compute the Calibre $q$-value

$$\widehat{q}_{jk} = \min \left\{ 1, \min_{\substack{t \in \mathcal{T} \\ t \leq |\widehat{T}_{jk}|}} \widehat{\mathrm{FDP}}(t) \right\}.$$

**return** Calibre $q$-values $\widehat{q}_{jk}$ for all $(j,k) \in \mathcal{P}$ and the significant CRE–gene link set $\widehat{\mathcal{S}}(\tau_q)$;

### S3 Supplementary Tables

Table S1: **Model specifications and test statistics of Calibre for context-dependent CRE–gene link inference.**

| **General model formulation**<br>$Y_{ik} \mid X_{ij}, c_i, \mathbf{z}_i \sim \mathrm{Pois}(\mu_{ijk}) \quad \text{or} \quad \mathrm{NB}(\mu_{ijk}, \phi_{jk}),$<br>$\log(\mu_{ijk}) = \alpha_{jk} + g_{jk}(c_i) + E_{jk}(c_i)X_{ij} + \boldsymbol{\gamma}_{jk}^{\top}\mathbf{z}_i,$<br>$\text{where} \quad E_{jk}(c_i) = \rho_{jk} + \boldsymbol{\beta}_{jk}^{\top}\mathbf{b}(c_i).$ | | | | | | **Hypothesis test**<br>$H_{0,jk}: \boldsymbol{\beta}_{jk} = \mathbf{0}$<br>versus<br>$H_{1,jk}: \boldsymbol{\beta}_{jk} \neq \mathbf{0}$ |
| --- | --- | --- | --- | --- | --- | --- |
| **Inference task** | **Biological context** $c_i$ | **Context basis vector** $\mathbf{b}(c_i)$[1] | **Baseline expression component** $g_{jk}(c_i)$ | **CRE–gene association** $E_{jk}(c_i)$ | **GLM formulation** $\log(\mu_{ijk})$ | **Test statistic** $\widehat{T}_{jk}$[2] |
| Cell-type-specific | Cell type label $c_0$ | $(1)$ | $0$ | $\beta_{jk}$ | $\alpha_{jk} + \beta_{jk}X_{ij} + \boldsymbol{\gamma}_{jk}^{\top}\mathbf{z}_i$ | Wald $z$-statistic<br>$\widehat{\beta}_{jk}/\,\mathrm{SE}(\widehat{\beta}_{jk})$ |
| Differential | Group membership $C_i \in \{0,1\}$ | $(C_i)$ | $\delta_{jk}C_i$ | $\rho_{jk} + \beta_{jk}C_i$ | $\alpha_{jk} + \delta_{jk}C_i$<br>$+ (\rho_{jk} + \beta_{jk}C_i)X_{ij} + \boldsymbol{\gamma}_{jk}^{\top}\mathbf{z}_i$ | Wald $z$-statistic<br>$\widehat{\beta}_{jk}/\,\mathrm{SE}(\widehat{\beta}_{jk})$ |
| Dynamic (quadratic; default) | Pseudotime $t_i$ | $\begin{pmatrix} t_i - a \\ (t_i - a)^2 \end{pmatrix}$ | $\delta_{1,jk}(t_i - a)$<br>$+ \delta_{2,jk}(t_i - a)^2$ | $\rho_{jk} + \beta_{1,jk}(t_i - a)$<br>$+ \beta_{2,jk}(t_i - a)^2$ | $\alpha_{jk} + \delta_{1,jk}(t_i - a) + \delta_{2,jk}(t_i - a)^2$<br>$+ \big\{\rho_{jk} + \beta_{1,jk}(t_i - a)$<br>$+ \beta_{2,jk}(t_i - a)^2\big\}X_{ij} + \boldsymbol{\gamma}_{jk}^{\top}\mathbf{z}_i$ | Joint Wald $\chi^2$ statistic<br>$\widehat{\boldsymbol{\beta}}_{jk}^{\top}\widehat{\mathbf{V}}_{jk}^{-1}\widehat{\boldsymbol{\beta}}_{jk}$ |
| Dynamic (spline; alternative) | Pseudotime $t_i$ | $\begin{pmatrix} s_1(t_i) - s_1(a) \\ \vdots \\ s_L(t_i) - s_L(a) \end{pmatrix}$ | $\sum_{\ell=1}^{L} \delta_{\ell,jk}\{s_\ell(t_i) - s_\ell(a)\}$ | $\rho_{jk} + \sum_{\ell=1}^{L} \beta_{\ell,jk}$<br>$\times \{s_\ell(t_i) - s_\ell(a)\}$ | $\alpha_{jk} + \sum_{\ell=1}^{L} \delta_{\ell,jk}\{s_\ell(t_i) - s_\ell(a)\}$<br>$+ \Big\{\rho_{jk} + \sum_{\ell=1}^{L} \beta_{\ell,jk}$<br>$\times \{s_\ell(t_i) - s_\ell(a)\}\Big\}X_{ij} + \boldsymbol{\gamma}_{jk}^{\top}\mathbf{z}_i$ | Approximate $\chi^2$ statistic for the smooth interaction term |

[1] $a$ is the mean pseudotime of the analyzed trajectory; $s_\ell(\cdot)$ is a thin-plate regression spline basis function, and $L$ is the basis dimension.

[2] For the quadratic model, $\widehat{\boldsymbol{\beta}}_{jk} = (\widehat{\beta}_{1,jk}, \widehat{\beta}_{2,jk})^{\top}$ and $\widehat{\mathbf{V}}_{jk}$ is its estimated covariance matrix. For the spline model, the test statistic is obtained from `mgcv::summary.gam` in R. The corresponding test statistics for the synthetic null data are computed in the same manner.

Table S2: **Publicly available scMultiome datasets and cell populations analyzed in this study.**

| Dataset | Tissue | Cell population | No. of cells | No. of candidate CRE–gene pairs | No. of donors | Reference |
|---|---|---|---|---|---|---|
| Arthritis | Joint | T cell | 8,881 | 215,762 | 12 | [3] |
| | | B cell | 2,807 | 246,362 | | |
| | | Myeloid cell | 7,338 | 418,450 | | |
| BMMC | Bone marrow mononuclear cells | T cell | 22,525 | 71,923 | 10 | [4] |
| | | B cell | 9,752 | 59,796 | | |
| | | Myeloid cell | 12,845 | 102,330 | | |
| | | Erythroid cell[a] | 8,996 | 94,347 | | |
| PBMC | Peripheral blood | T cell | 6,176 | 179,748 | 1 | [1] |
| | | B cell | 934 | 243,549 | | |
| | | Myeloid cell | 4,042 | 283,714 | | |
| DOGMA-seq (control) | Peripheral blood | T cell | 6,499 | 136,057 | 1 | [5] |
| | | B cell | 345 | 228,315 | | |
| | | Myeloid cell | 97 | 338,449 | | |
| DOGMA-seq (stimulated) | Peripheral blood | T cell | 4,930 | 162,541 | 1 | [5] |
| | | B cell | 214 | 300,339 | | |
| | | Myeloid cell | 81 | 292,459 | | |
| SHARE-seq | GM12878 cell line | LCL (B cell) | 18,477 | 28,171 | 1[b] | [6] |
| Pituitary | Pituitary | Corticotropes | 898 | 153,610 | 1 | [7] |
| | | Gonadotropes | 4,767 | 167,096 | | |
| | | Lactotropes | 1,222 | 148,575 | | |
| | | Somatotropes | 2,617 | 158,249 | | |
| | | Thyrotropes | 988 | 150,830 | | |
| | | Stem cells | 1,799 | 137,950 | | |
| Brain | Brain | Excitatory neurons | 39,884 | 381,407 | 15 | [2] |
| | | Inhibitory neurons | 16,331 | 180,444 | | |
| | | Astrocytes | 6,255 | 156,901 | | |
| | | Microglia | 3,179 | 86,436 | | |
| Kidney | Kidney | Thick ascending limb cells | 10,023 | 220,367 | 12 | [8] |
| | | Principal cells | 1,489 | 110,833 | | |
| | | Connecting tubule cells | 1,802 | 162,745 | | |
| | | Distal convoluted tubule cells | 2,986 | 159,668 | | |
| Heart | Heart | Fibroblasts | 42,479 | 143,969 | 10 | [9] |
| | | Ventricular cardiomyocytes | 35,284 | 368,887 | | |
| | | Atrial cardiomyocytes | 14,163 | 306,906 | | |
| Skin | Fetal skin | Fibroblasts | 29,157 | 11,571 | 3 | [10] |
| | | Keratinocytes | 6,723 | 28,053 | | |
| | | Vascular endothelial cells | 4,889 | 42,995 | | |
| | | Melanocytes | 1,878 | 27,124 | | |
| HSPC | Bone marrow | HSC–EryP trajectory | 79,013 | 227,701 | 4 | [11] |
| | | HSC–MkP trajectory | 71,523 | 233,322 | | |

[a]The erythroid cell population was included specifically for the HBB case study in Fig. 3d and was not included in the systematic cell-type-specific link evaluations in Fig. 2. [b]The SHARE-seq dataset comprises cells from a single lymphoblastoid cell line (GM12878).

Table S3: **Quality-control criteria for the publicly available scMultiome datasets analyzed in this study.**

| Dataset | RNA count | ATAC count | Nucleosome signal | TSS enrichment |
| --- | --- | --- | --- | --- |
| Arthritis | Post-QC data provided[1] | | | |
| BMMC | Post-QC data provided | | | |
| PBMC | $> 1,000$<br>$< 25,000$ | $> 1,000$<br>$< 100,000$ | $< 2$ | $> 1$ |
| DOGMA-seq (control) | $> 1,000$<br>$< 25,000$ | $> 1,000$<br>$< 100,000$ | $< 2$ | $> 1$ |
| DOGMA-seq (stimulated) | $> 1,000$<br>$< 25,000$ | $> 1,000$<br>$< 100,000$ | $< 2$ | $> 1$ |
| SHARE-seq | $> 200$<br>$< 25,000$ | $> 200$<br>$< 100,000$ | $< 2$ | $> 0.5$ |
| Pituitary | $> 1,000$<br>$< 25,000$ | $> 1,000$<br>$< 100,000$ | $< 2$ | $> 1$ |
| Brain | Post-QC data provided | | | |
| Kidney | Post-QC data provided | | | |
| Heart | Post-QC data provided | | | |
| Skin | Post-QC data provided | | | |
| HSPC | Post-QC data provided | | | |

[1] “Post-QC data provided” indicates that the data released by the original studies after quality control were used.

Table S4: **Biologically relevant GWAS trait panels used for the primary enrichment analysis.**

| Dataset(s) | FinnGen traits | UK Biobank traits |
| --- | --- | --- |
| Arthritis, BMMC, PBMC, Dogma_CTRL, Dogma_STIM | AUTOIMMUNE; G6_MS; J10_ASTHMA_MAIN_EXMORE; K11_IBD_STRICT; M13_RHEUMA; T1D | AID_Combined; Asthma; Baso; CRP; Eosino; IBD; Lym; Mono; Neutro; T2D; WBC |
| Brain | G6_ALZHEIMER; G6_MIGRAINE | Alzheimer_LTFH |
| Heart | CARDIAC_ARRHYTM; CONGEN_HEART_ARTER; I9_CARDMYO; I9_CHD; I9_HEARTFAIL; I9_HYPERTROCARDMYOP; I9_NONISCHCARDMYOP | AFib; CAD; DBP; SBP |
| Skin | C3_MELANOMA_SKIN_EXALLC; C3_OTHER_SKIN_EXALLC; C3_SKIN_EXALLC; L12_ACNE; L12_ATOPIC; L12_PSORI_VULG; L12_PSORIASIS; L12_URTICARIA | Balding_Type4; Fibroblastic_Disorders |
| Kidney | N14_CHRONKIDNEYDIS; N14_HYDRONEPHR; N14_NEPHROTICSYND; N14_PYELONEPHR; N14_RENALTUB; Q17_CYSTIC_KIDNEY_DISEA; Z21_KIDNEY_TRANSPLANT_STATUS | eGFR; eGFRcys; UA; Urea |
| Pituitary | CD2_BENIGN_PITUITARY_CRANIPHAR; E4_CUSHING; E4_PITUDISNAS; E4_ANTIDIU; N14_GALACTORRHEA | Age_at_Menarche; Age_at_Menopause; IGF1; SHBG; Testosterone |

### S4 Supplementary Figures

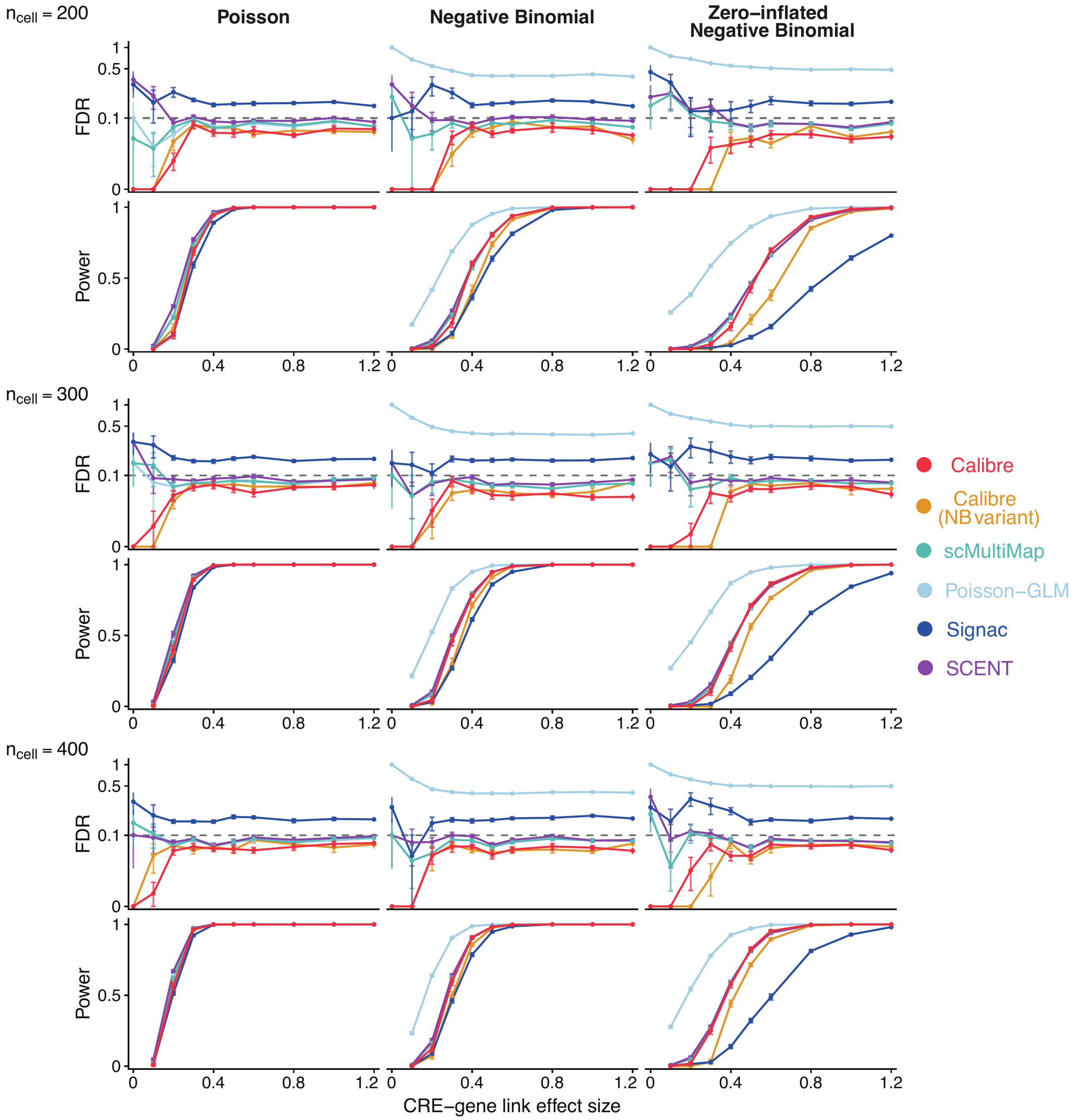

Fig. S1: **Model-based simulation results for cell-type-specific CRE–gene link inference across cell numbers.** FDR and power under Poisson, NB, and zero-inflated NB data-generating models for $n_{\text{cell}} = 200$, 300, and 400 across a range of CRE–gene link effect sizes, averaged over 30 replicates. Error bars indicate standard errors across replicates. The dashed horizontal line indicates the target FDR level of 0.1.

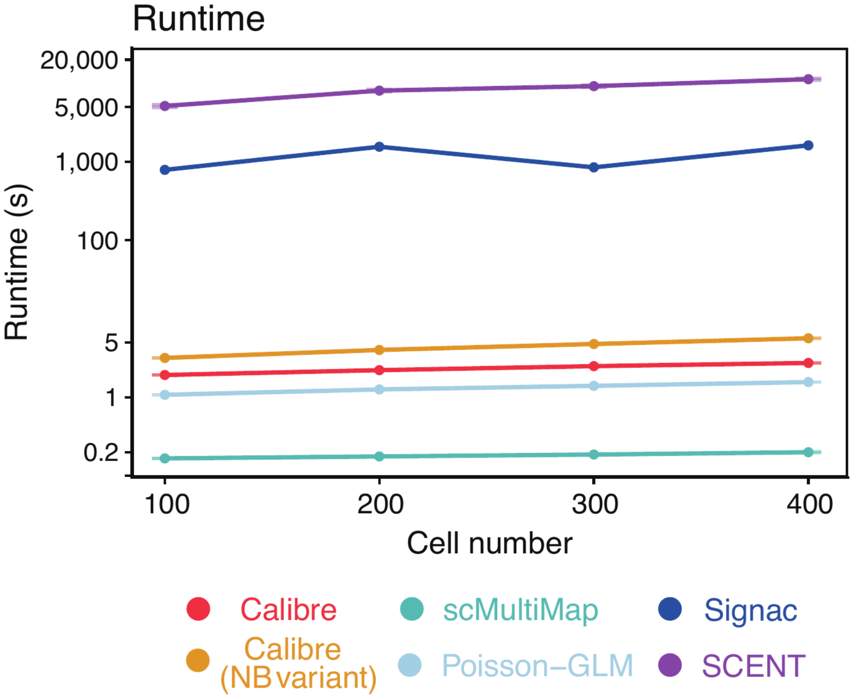

Fig. S2: **Runtime comparison across methods.** Runtime for CRE–gene link inference across increasing numbers of cells in model-based simulations. The $y$-axis is shown on a logarithmic scale.

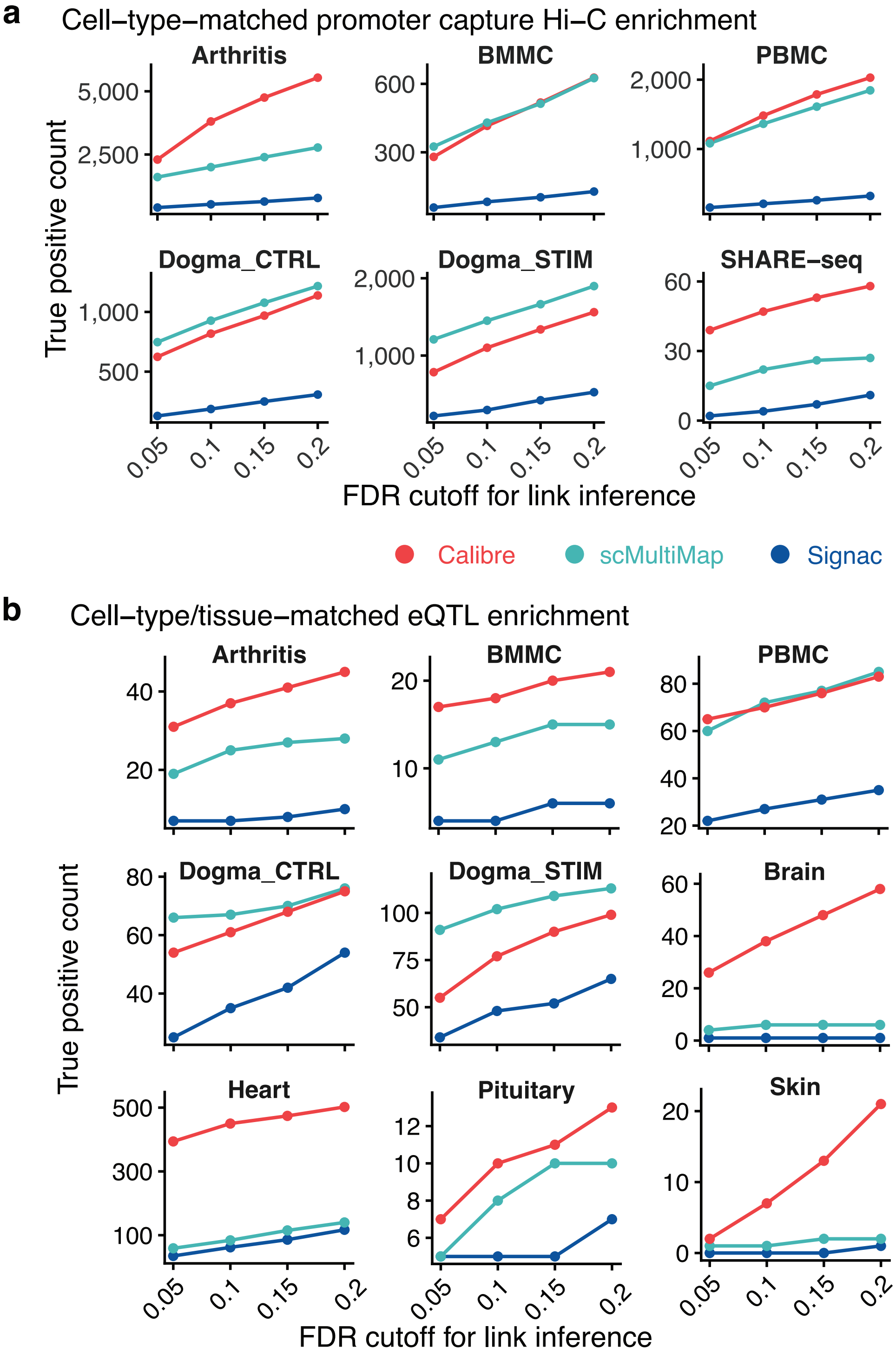

Fig. S3: **Evaluation of CRE–gene links by orthogonal evidence from PCHi-C and eQTL data** **(a)** Enrichment of significant CRE–gene pairs for cell-type-matched PCHi-C interactions across six immune-related datasets. **(b)** Enrichment of significant CRE–gene pairs for fine-mapped eQTLs (OneK1K for the immune-related datasets and GTEx for the remaining tissue datasets). In both **(a)** and **(b)**, the $y$-axis shows the true positive count in the one-sided Fisher exact test across significance FDR cutoffs.

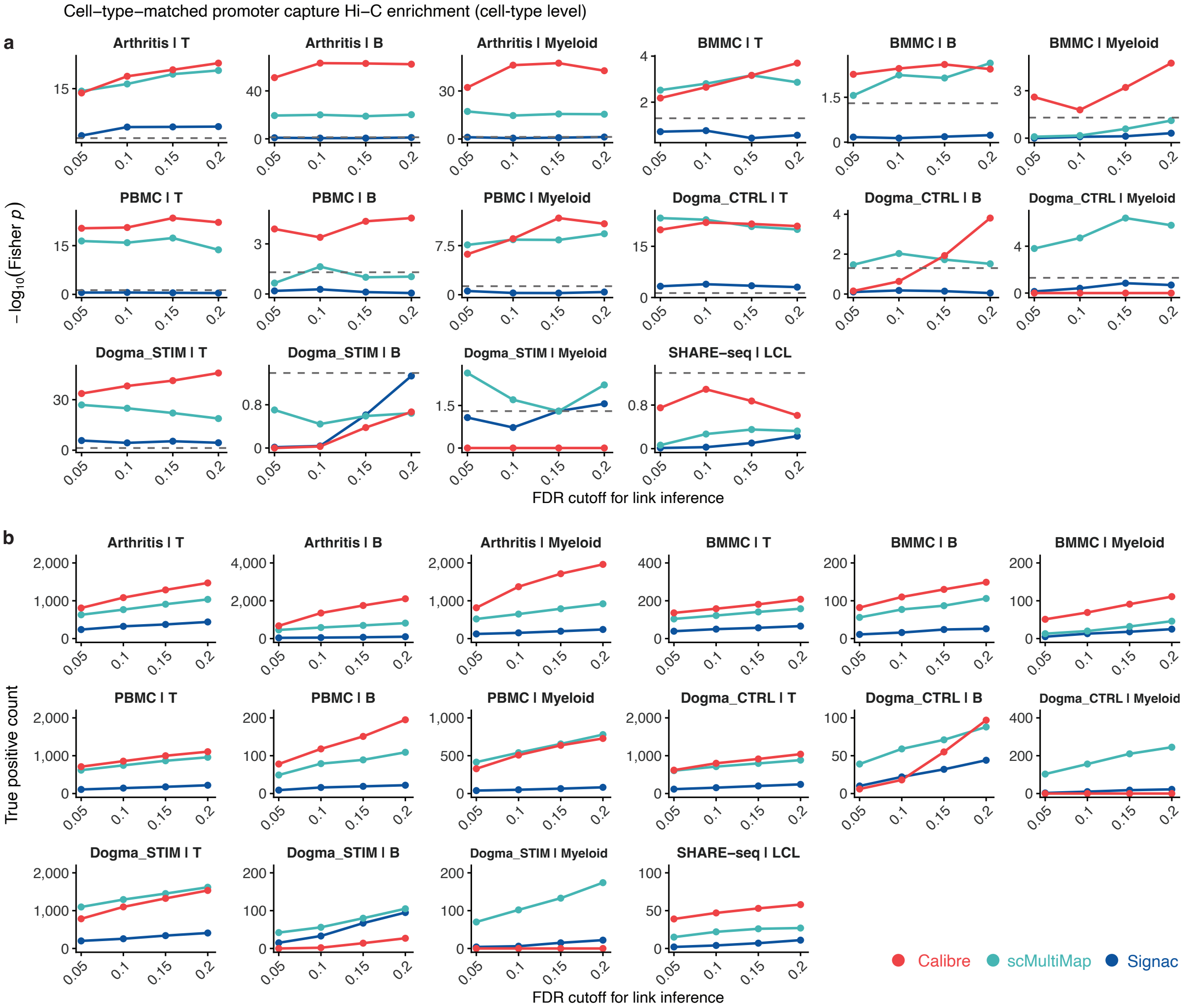

Fig. S4: **Evaluation of CRE–gene links by orthogonal evidence from PCHi-C at the cell-type level.** Enrichment of significant CRE–gene pairs for cell-type-matched PCHi-C interactions across cell types in six immune-related datasets. The $y$-axis shows **(a)** $-\log_{10}$ of the one-sided Fisher exact $p$-value and **(b)** the true positive count in the one-sided Fisher exact test across significance FDR cutoffs.

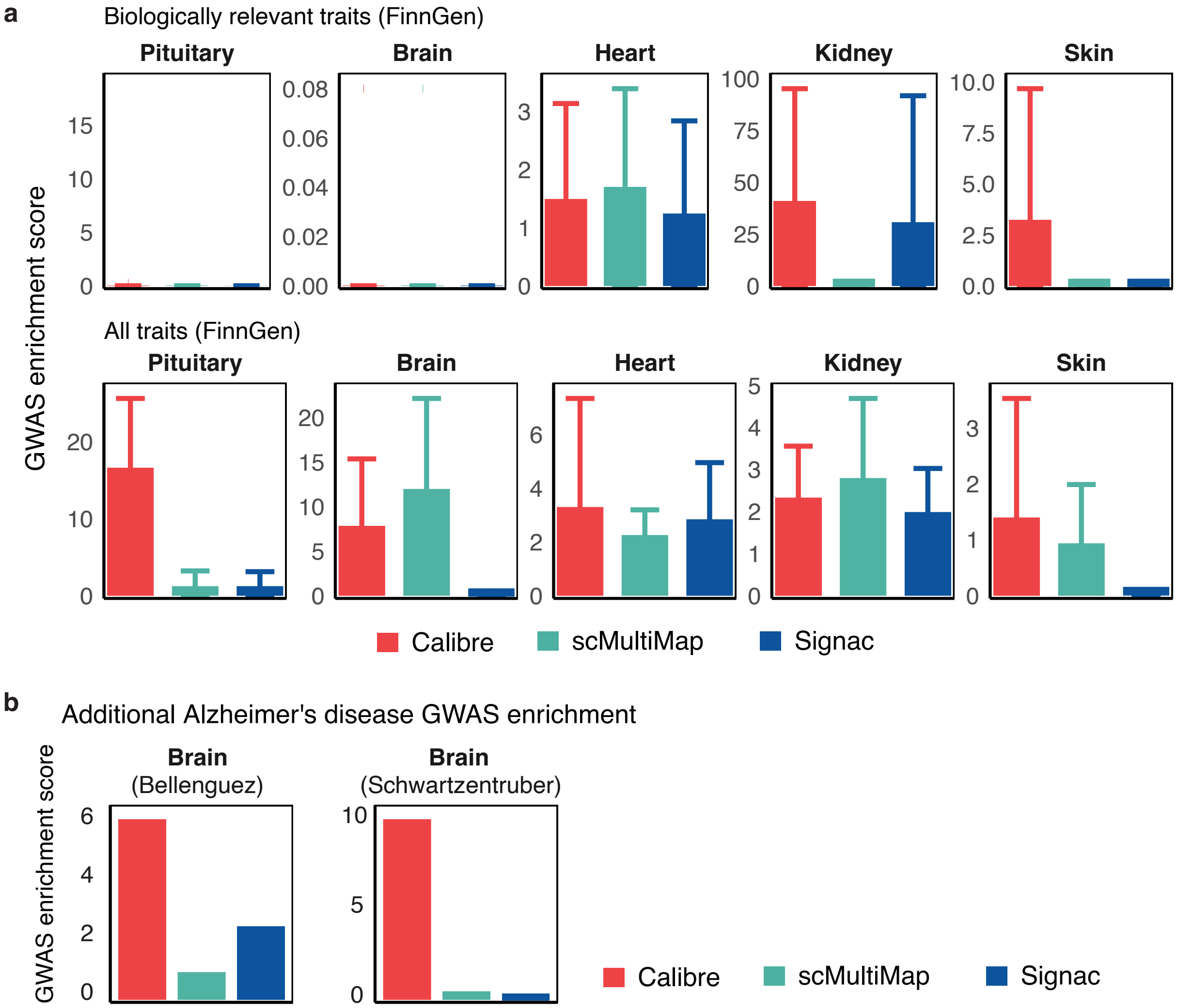

Fig. S5: **Enrichment of method-specific CREs for fine-mapped GWAS variants.** **(a)** GWAS variant enrichment across five tissue datasets using biologically relevant traits (top) and all available traits (bottom) from FinnGen. Bars show the overall enrichment score averaged across traits, and error bars indicate 95% confidence intervals obtained by bootstrap resampling of traits. **(b)** Enrichment for genome-wide significant Alzheimer's disease GWAS variants ($p < 5 \times 10^{-8}$) from Bellenguez et al. [12] and Schwartzentruber et al. [13] in the brain dataset.

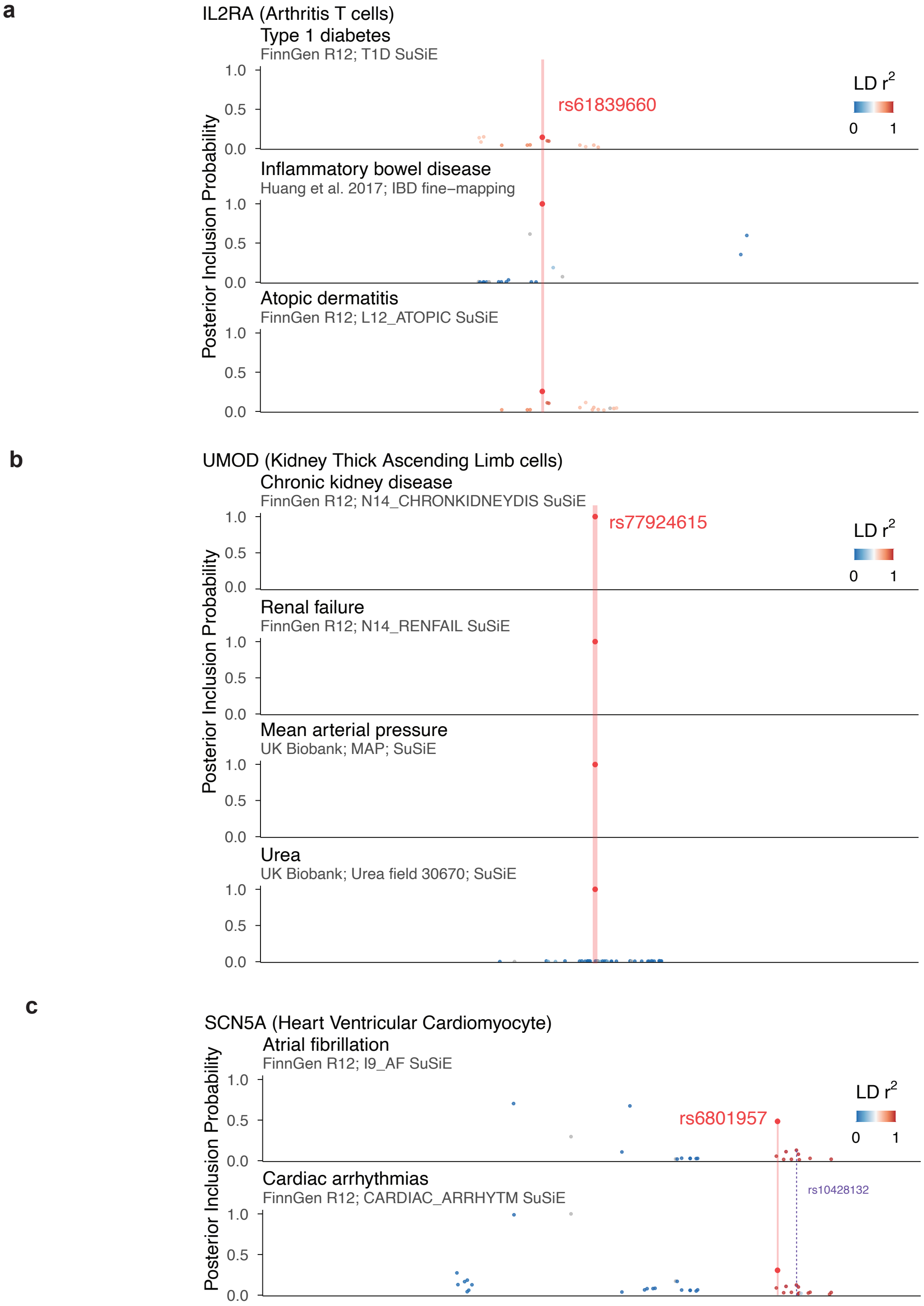

Fig. S6: **GWAS fine-mapping results for disease-associated variants prioritized by Calibre.** Regional posterior inclusion probability (PIP) plots for **(a)** the *IL2RA* locus, **(b)** the *UMOD* locus, and **(c)** the *SCN5A–SCN10A* locus, corresponding to Fig. 3a–c, respectively. The $x$-axis represents genomic position, and the $y$-axis shows fine-mapping PIP. Data sources and fine-mapping methods are indicated in the individual panel subtitles. Dot colors indicate linkage disequilibrium (LD) $r^2$ with the highlighted variant, marked by the red vertical line.

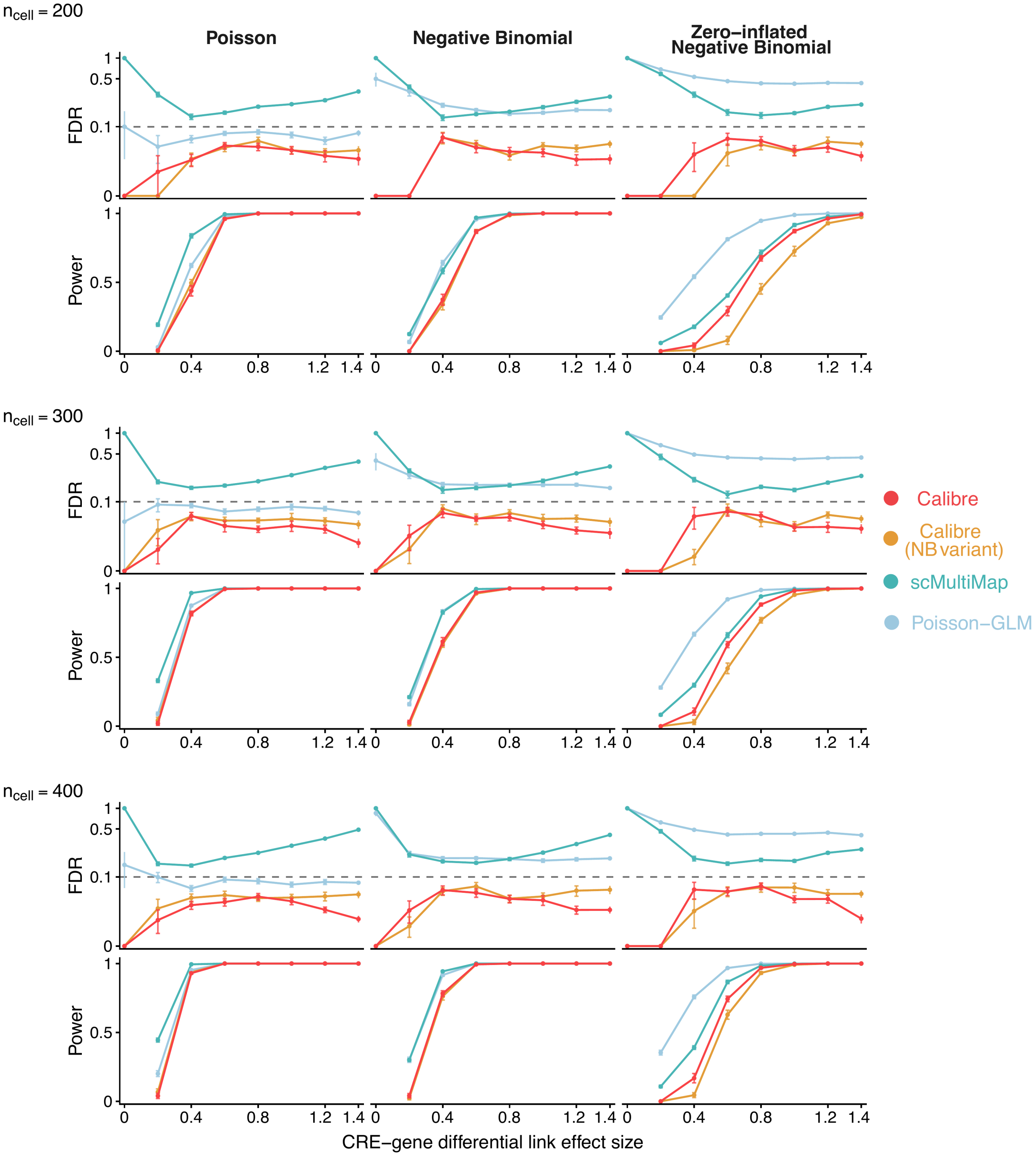

Fig. S7: **Model-based simulation results for differential CRE–gene link inference across cell numbers.** FDR and power under Poisson, NB, and zero-inflated NB data-generating models for $n_{\text{cell}} = 200$, 300, and 400 across a range of differential link effect sizes, averaged over 30 replicates. Error bars indicate standard errors across replicates. The dashed horizontal line indicates the target FDR level of 0.1.

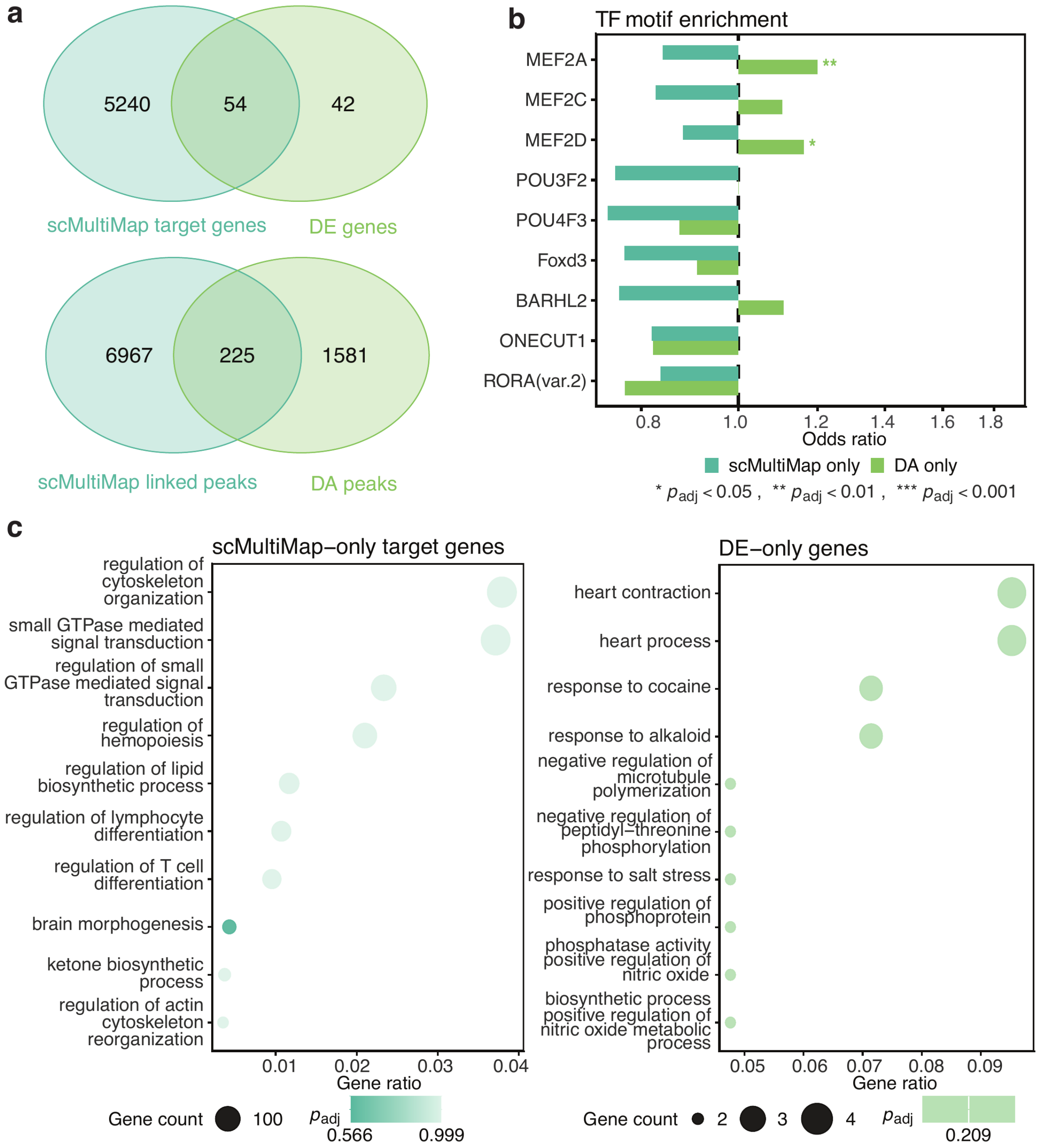

Fig. S8: **Downstream characterization of scMultiMap differential CRE–gene links in excitatory neurons.** **(a)** Overlap of scMultiMap differential-link target genes with DE genes (top) and scMultiMap linked peaks with DA peaks (bottom) in excitatory neurons. **(b)** TF motif enrichment in scMultiMap-only linked peaks compared with DA-only peaks. **(c)** GO enrichment of scMultiMap-only differential-link target genes (left) and DE-only genes (right) in excitatory neurons. No GO terms reached significance at adjusted $p < 0.05$ for either gene set; the ten terms with the smallest adjusted $p$-values are shown.

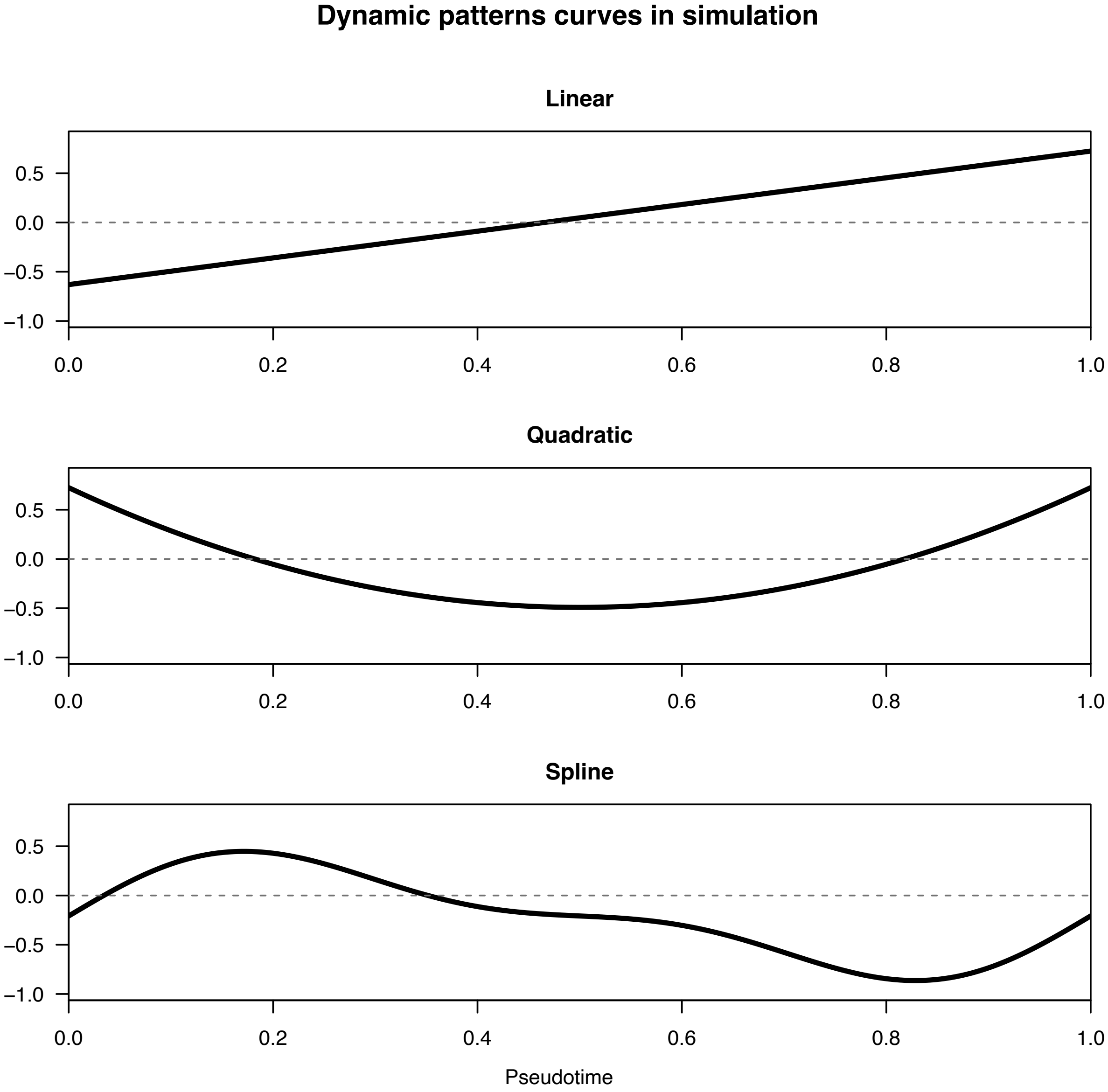

Fig. S9: **Dynamic CRE–gene link patterns used in model-based simulations.** Three pseudotime-dependent dynamic-link patterns were considered: linear (top), quadratic (middle), and spline (bottom).

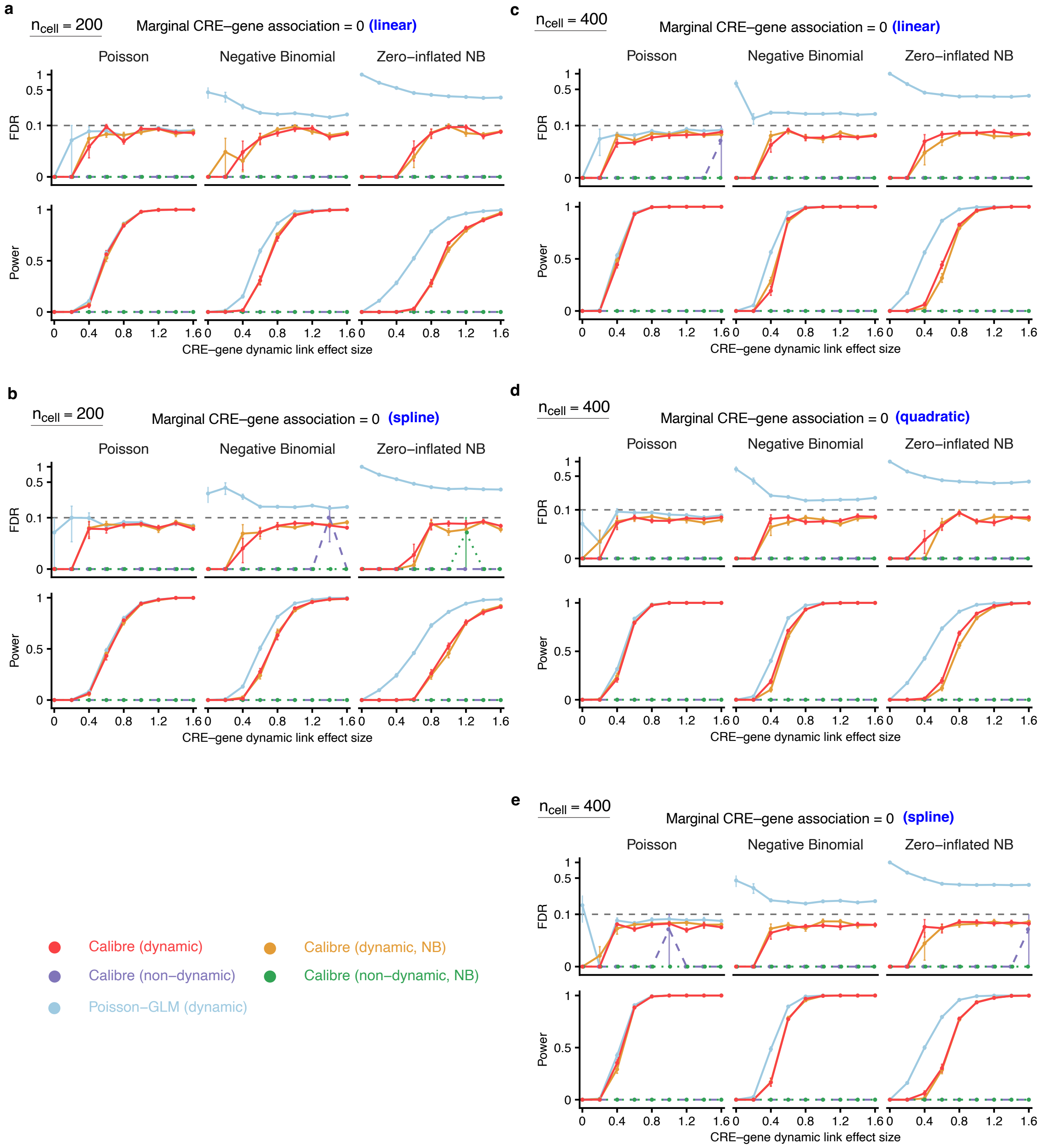

Fig. S10: **Model-based simulation results for dynamic CRE–gene link inference with 200 and 400 cells.** FDR and power of dynamic and non-dynamic inference methods under Poisson, NB, and zero-inflated NB data-generating models with different dynamic-link patterns across a range of dynamic link effect sizes, averaged over 30 replicates. **(a,b)** Linear and spline dynamic patterns, respectively, with $n_{\text{cell}} = 200$. **(c–e)** Linear, quadratic, and spline dynamic patterns, respectively, with $n_{\text{cell}} = 400$. All simulated dynamic links have zero marginal CRE–gene associations. Error bars indicate standard errors across replicates. Dashed horizontal lines indicate the target FDR level of 0.1.

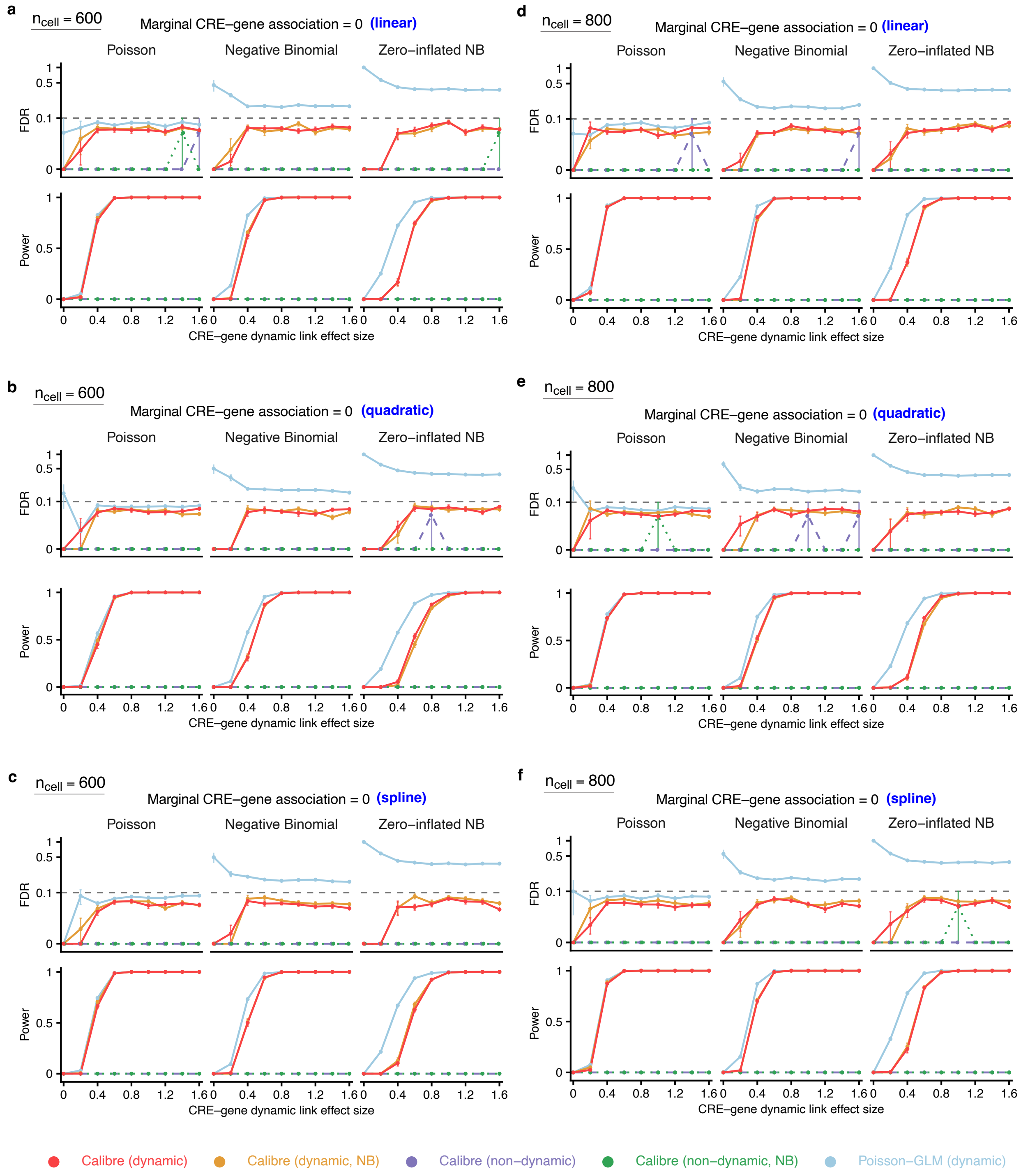

Fig. S11: **Model-based simulation results for dynamic CRE–gene link inference with 600 and 800 cells.** FDR and power of dynamic and non-dynamic inference methods under Poisson, NB, and zero-inflated NB data-generating models with different dynamic-link patterns across a range of dynamic link effect sizes, averaged over 30 replicates. **(a–c)** Linear, quadratic, and spline dynamic patterns, respectively, with $n_{\text{cell}} = 600$. **(d–f)** Linear, quadratic, and spline dynamic patterns, respectively, with $n_{\text{cell}} = 800$. All simulated dynamic links have zero marginal CRE–gene associations. Error bars indicate standard errors across replicates. Dashed horizontal lines indicate the target FDR level of 0.1.

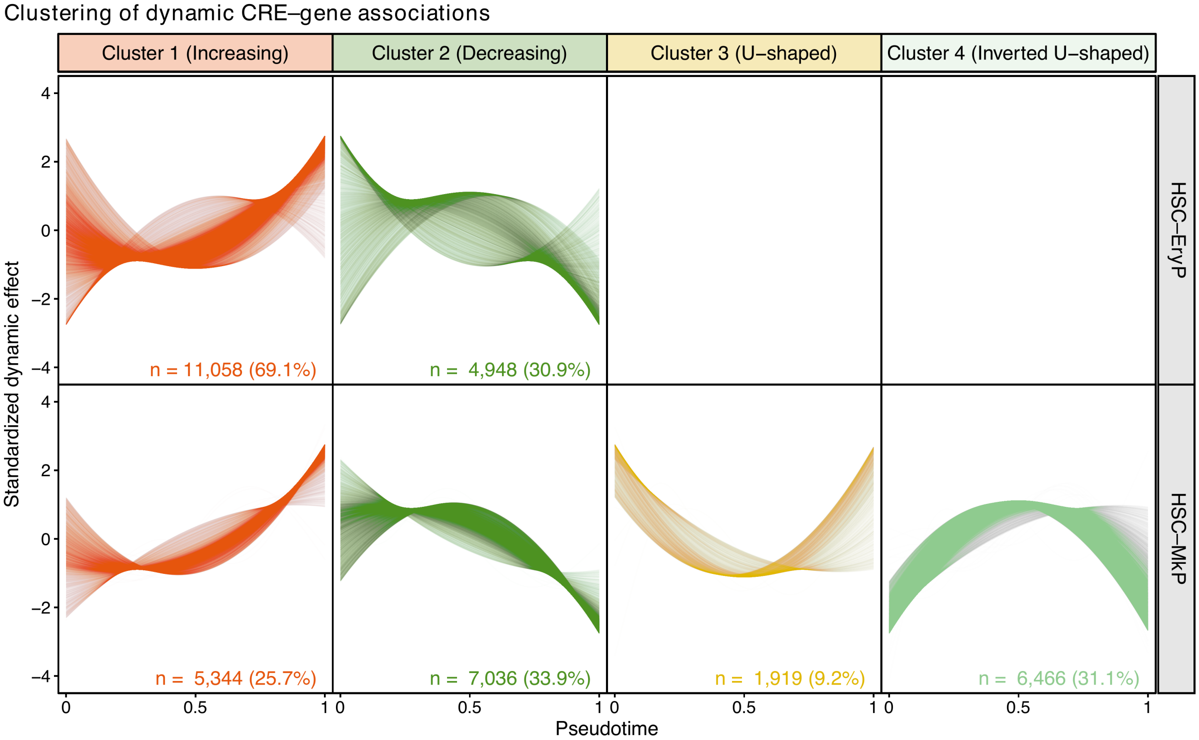

Fig. S12: **Clustering of dynamic CRE–gene association patterns during hematopoietic differentiation.** Clustering of standardized dynamic CRE–gene association trajectories along the HSC–EryP (top) and HSC–MkP (bottom) lineages. Two temporal patterns (increasing and decreasing) were identified along the HSC–EryP lineage, whereas four patterns (increasing, decreasing, U-shaped, and inverted-U-shaped) were identified along the HSC–MkP lineage. The number and percentage of significant dynamic links in each cluster are indicated.

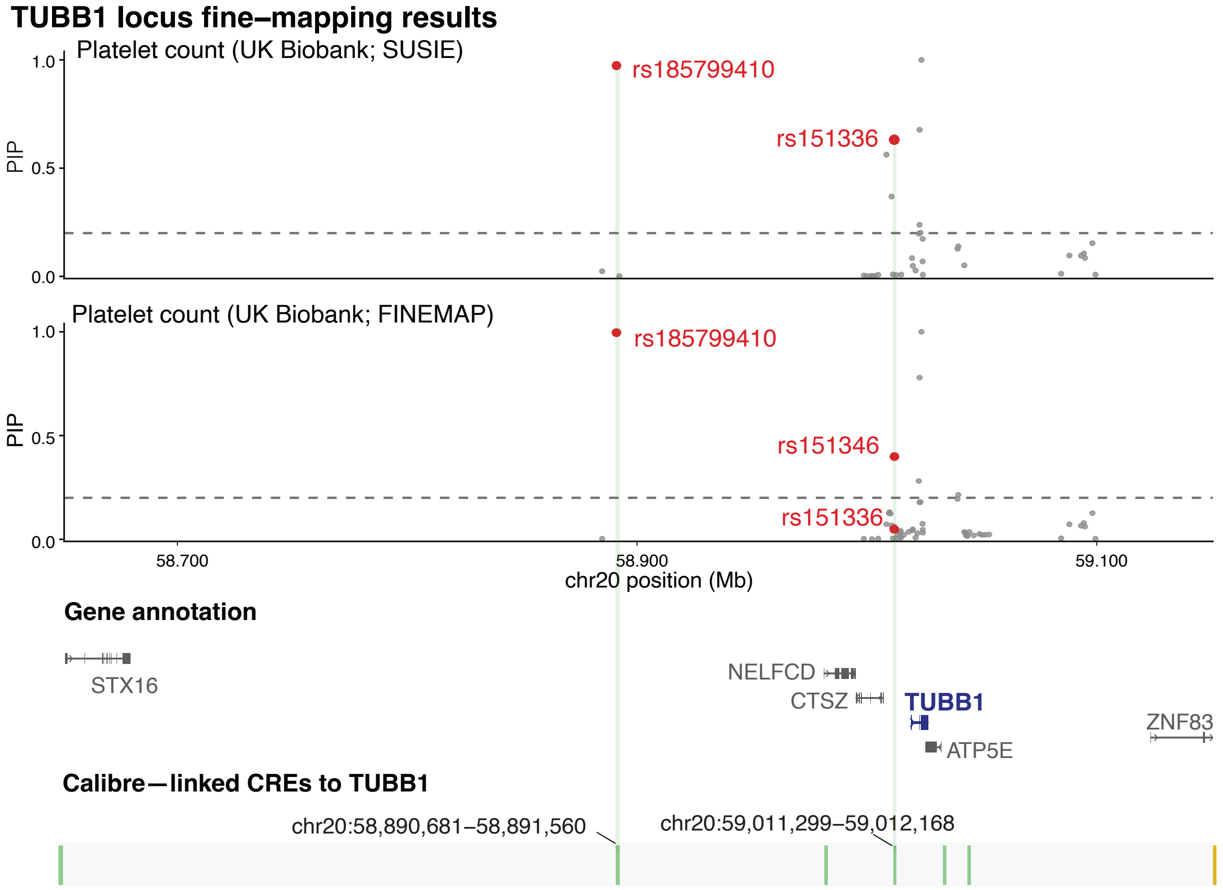

Fig. S13: **Fine-mapping results for platelet count at the *TUBB1* locus.** Regional fine-mapping results for platelet count from UK Biobank, showing posterior inclusion probabilities (PIPs) estimated by SuSiE (top) and FINEMAP (middle). The highlighted variants include rs185799410 (SuSiE PIP = 0.974; FINEMAP PIP = 0.996), rs151336 (SuSiE PIP = 0.631), and rs151346 (FINEMAP PIP = 0.399). The dashed horizontal lines indicate a PIP threshold of 0.2. Gene annotations and genomic positions of CREs linked to *TUBB1* by Calibre are shown below.

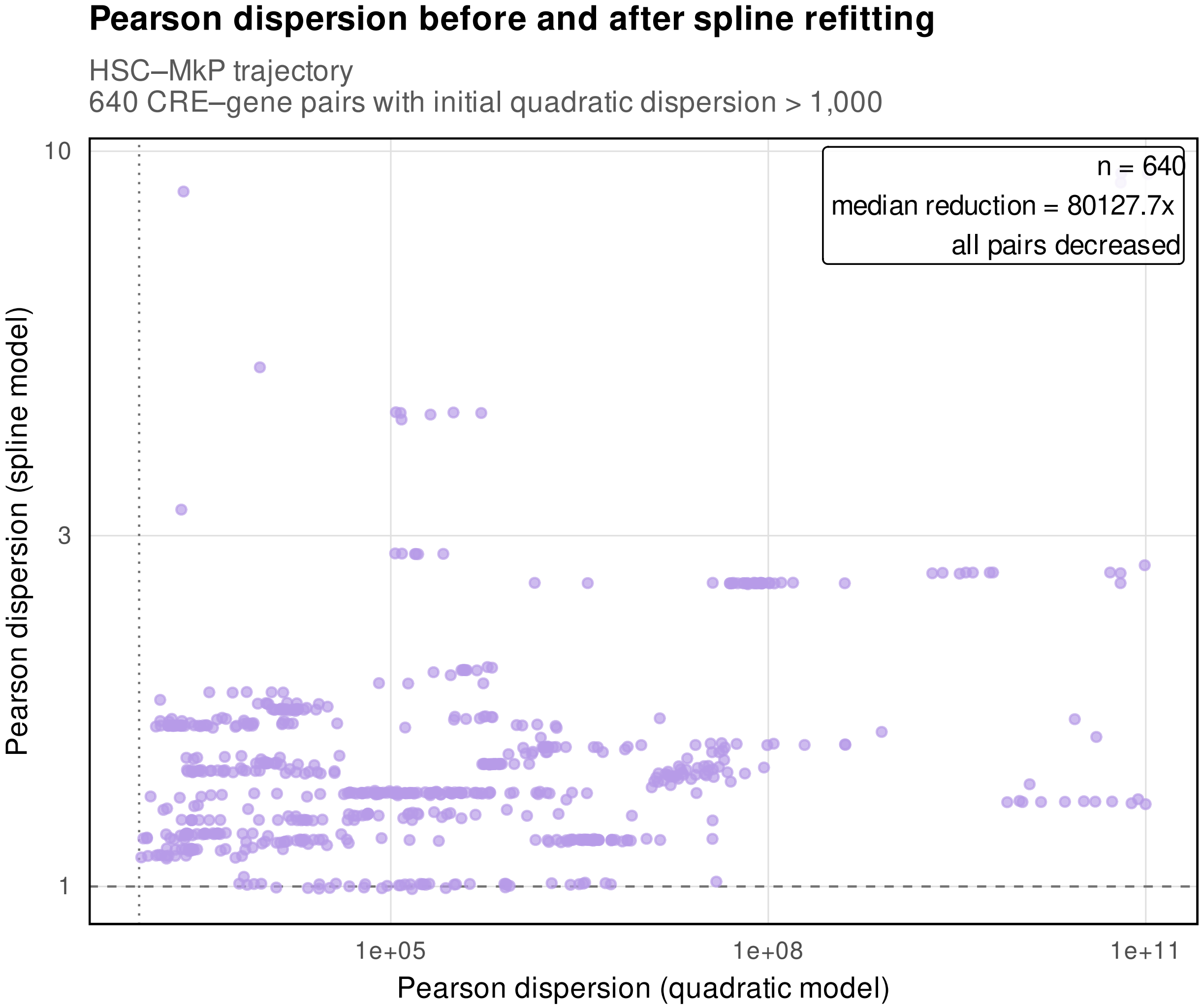

Fig. S14: **Spline refitting reduces excessive Pearson dispersion in quadratic models for dynamic link inference.** Pearson dispersion before (quadratic Poisson model) and after (spline Poisson model) refitting for the 640 CRE–gene pairs with initial Pearson dispersion exceeding 1,000 along the HSC–MkP trajectory in the HSPC dataset. Each point represents a CRE–gene pair. The vertical dotted line indicates the refitting threshold (1,000), and the horizontal dashed line indicates the expected Pearson dispersion of one under a correctly specified Poisson model. Both axes are on a logarithmic scale. Spline refitting reduced Pearson dispersion for all 640 pairs, with a median fold reduction of approximately $8.0 \times 10^4$.
